# IFT train remodeling exposes a cryptic dynein-2 activator

**DOI:** 10.64898/2026.12.07.771899

**Authors:** Francisco Gonçalves-Santos, Mert Golcuk, Aakash G. Mukhopadhyay, Fareeda E. Abu-Juam, Mert Gur, Katerina Toropova, Anthony J. Roberts

## Abstract

Bidirectional transport requires motors of opposite directionality to act at the right place and time. The precise reversal of intraflagellar transport (IFT) trains at the ciliary tip has exemplified this problem for more than two decades. Autoinhibited dynein-2 is carried to the tip on trains of IFT-A and -B complexes by kinesin-2, before powering the return journey, yet what activates dynein-2 has remained unknown. Here we find that train remodeling exposes a cryptic dynein-2 activator: a conserved 11-kDa segment of IFT-B protein IFT54 that is buried in anterograde trains but accessible in the retrograde architecture. This segment is necessary and sufficient to activate purified human dynein-2, binding beside a hinge in the motor tail to promote its straightening and allosteric separation of the inhibited motor domains. Unlike the megadalton-sized dynactin scaffold that activates dynein-1, this compact activator operates as a flexible modular tether, a geometry that can allow motors attached to the antiparallel retrograde train to align with the microtubule. Thus, remodeling converts the IFT train into a directional switch.

## Introduction

Many cellular cargoes recruit motors of opposite directionality, creating a general need to coordinate their activities^1^. Intraflagellar transport (IFT) is a strikingly choreographed example^2^. IFT trains, polymers of IFT-A and IFT-B complexes, carry structural and signaling proteins into and out of cilia along axonemal microtubules. Kinesin-2 drives anterograde trains from the cell body to the ciliary tip, where they unload cargo, remodel, and return with a distinct set of cargoes under the power of dynein-2^3–5^. Because IFT builds cilia and defines their signaling composition, failure of this cycle causes severe developmental and degenerative disorders^6^.

The directional switch, known as IFT turnaround, poses a central regulatory problem^1^. Dynein-2 must remain inactive while kinesin-2 carries it to the tip, then engage the microtubule and generate sustained (processive) movement for the return journey. Dynein-2 is intrinsically autoinhibited^7^: its two motor domains stack against one another, while its asymmetric tail forms multivalent contacts with the periodic IFT-B array of the anterograde train^8,9^. This arrangement suppresses microtubule binding and is tailored for transport as a kinesin-2 cargo. Yet separating the motor domains in artificial dimers is insufficient for processive motility^7^, implying that activation requires a further structural transition. Activation of cytoplasmic dynein-1 provides a paradigm in which an activating cargo adaptor recruits the motor to the megadalton-sized dynactin scaffold^10,11^, templating its heavy chains for processive movement^12,13^. Dynein-2 neither associates with dynactin nor encounters it within cilia^14^. Genetic studies instead implicate IFT-A in retrograde transport^15^, making it a prime candidate to activate dynein-2, but mutations in several IFT-B subunits and the tip-localized kinase ICK also disrupt retrograde IFT^16^, and whether any of these factors directly activates dynein-2 remains unresolved.

Structures of retrograde IFT trains sharpen this question. At the tip, IFT-A and IFT-B reorganize into a polymer with longer axial spacing and a radically different, antiparallel architecture^17^. This apolar symmetry is difficult to reconcile with rigidly attached motors on a train that moves in one direction. Remodeling should release dynein-2 by dismantling the anterograde geometry that accommodates its inhibited state^8,17^, but it does not explain what activates the motor or how it remains coupled to the returning train. Dynein-2 has not been resolved in retrograde train structures, and its binding site there remains unknown. A mechanism must therefore connect train remodeling, dynein-2 activation, and motor attachment for retrograde transport.

Here, we combine *in vitro* reconstitution, live-cell imaging, and structural analysis to identify the dynein-2 activator as a cryptic 11-kDa segment of IFT-B protein IFT54. We define its allosteric mechanism of action and show how IFT train remodeling exposes it for a precise switch in transport directionality.

## Results

### Motor-domain unstacking partially activates dynein-2

We previously established a purification system for human dynein-2, a 1.4 MDa holoenzyme of two heavy chains (DHC2), two light-intermediate chains (LIC3), two different intermediate chains (WDR60 and WDR34) and associated light chains^8,18^. The AAA+ motor domains stack against one another and inhibit activity. To examine the requirements for dynein-2 holoenzyme activation, we introduced two charge-reversal substitutions and one alanine substitution (D1406R, Q1407A, and R1410E) at the motor-motor interface, generating the RAE mutant (Fig. 1A,B). Wild-type (WT) or RAE DHC2 was coexpressed in insect cells with the associated dynein-2 subunits, which copurified as a complex (Fig. 1C and Fig. S1A). Single-particle negative-stain electron microscopy (EM) showed that the RAE substitutions unstacked the motor domains while preserving dimerization through the tail (Fig. 1D and Fig. S1B,C).

**Fig 1.**
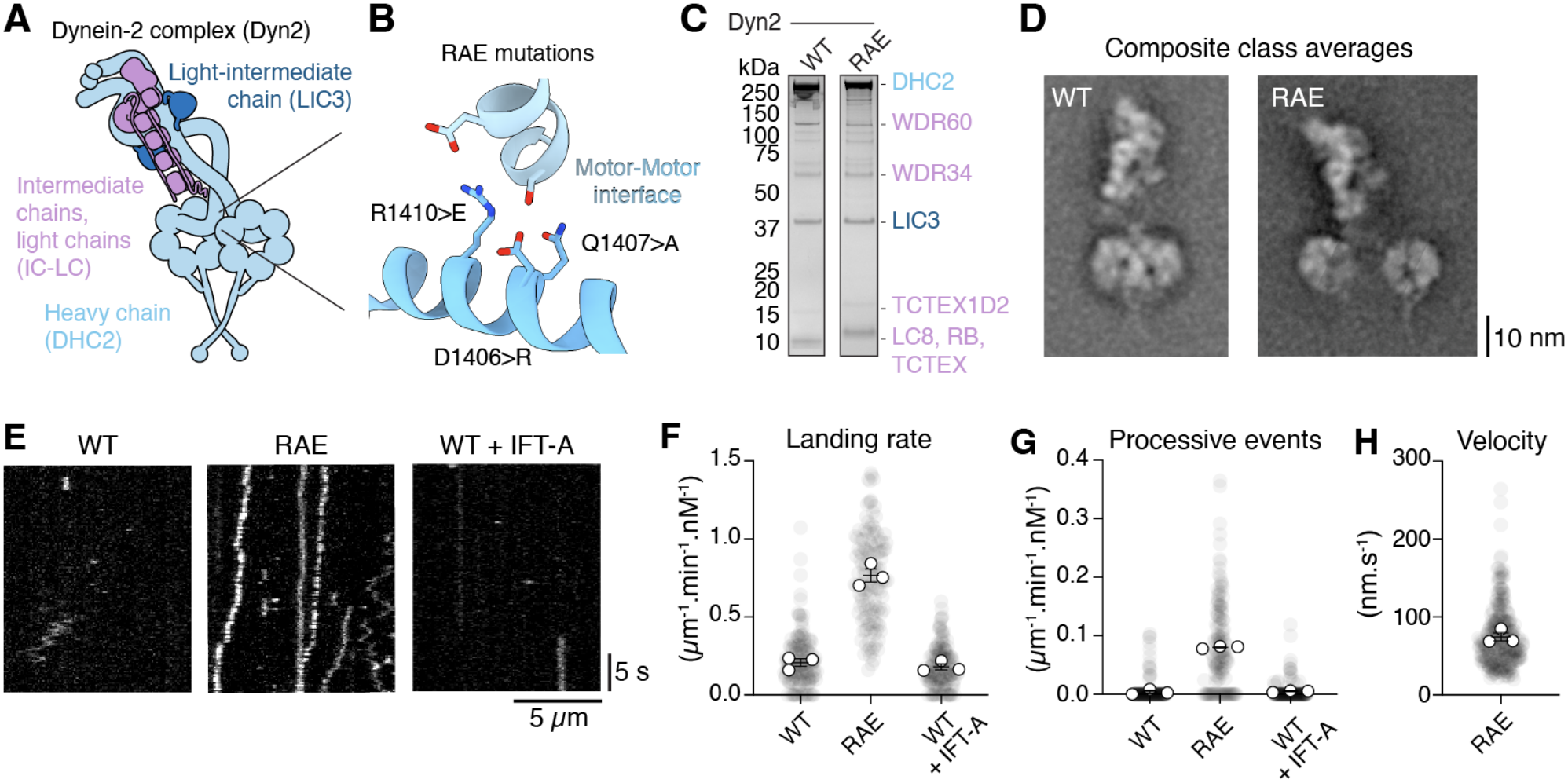
Dynein-2 is partially activated by unstacking its motor domains but not by the IFT-A complex. **A)** Schematic of the dynein-2 complex (Dyn2) in its auto-inhibited state with stacked motor domains. **B)** Depiction of amino acids at the motor-motor interface mutated to confer unstacking. **C)** SDS-PAGE of purified WT and RAE Dyn2 (Fig. S1A). **D)** Composite EM class averages of WT and RAE Dyn2 (Fig. S1B,C). **E)** Kymographs of TMR-labeled WT Dyn2 (left), RAE Dyn2 (middle), and 1:5 mix of WT Dyn2 and IFT-A (right) (Fig. S1D,E). **F)** Microtubule landing rate of Dyn2 WT, RAE and WT+IFT-A expressed per micrometer microtubule per minute per nM Dyn2. Average values per microtubule, gray circles; averages from each replicate, white circles. Black lines, mean (±SEM). WT n = 154 microtubules, RAE n = 143 microtubules, WT + IFT-A n = 152 microtubules, three technical replicates. One-way ANOVA followed by Kruskal-Wallis test values, WT vs RAE p < 0.0001, WT vs WT + IFT-A p > 0.05. **G)** Number of processive events for Dyn2 WT, RAE and WT+IFT-A per micrometer microtubule per minute per nM Dyn2. Average values per microtubule, gray circles; averages from each replicate, white circles. Black lines, mean (±SEM). WT n = 154 microtubules, RAE n = 143 microtubules, WT + IFT-A n = 152 microtubules, three technical replicates. One-way ANOVA followed by Kruskal-Wallis test values, WT vs RAE p < 0.0001, WT vs WT + IFT-A p > 0.05. **H)** Velocity of RAE Dyn2 processive events. Individual data points, gray circles; averages from each replicate, white circles. Black lines, mean (±SEM). n = 303 molecules, three technical replicates.

We compared the motility of WT and RAE dynein-2 by single-molecule total internal reflection fluorescence (TIRF) microscopy. WT dynein-2 was strongly autoinhibited and showed only diffusive or brief static encounters with microtubules (Fig. 1E). The RAE mutant landed more frequently on microtubules, consistent with increased availability of its microtubule-binding domains (Fig. 1E,F). These encounters were either diffusive or directed toward the microtubule minus end (Fig. 1E,G). Processive RAE molecules moved at 74.5 ± 5.2 nm s^-1^ (mean ± SEM) (Fig. 1H), slower than retrograde IFT in mammalian cells (140 to 700 nm s^-1^) ^19^. Thus, motor-domain unstacking in the holoenzyme permits processive movement but is insufficient for robust dynein-2 activation.

### IFT-A does not directly activate dynein-2

The 0.7-MDa IFT-A complex has been strongly linked to retrograde motility by genetic studies^20–22^. To test whether IFT-A directly activates dynein-2, we purified the six-subunit human complex using our established expression system^23^ (Fig. S1D,E). IFT-A, even at a fivefold molar excess, had no detectable effect on dynein-2 landing or processive motility (Fig. 1E–G). Together with visual immunoprecipitation studies that did not detect a direct interaction between dynein-2 and IFT-A^24^, these reconstitutions indicate that IFT-A, while required for retrograde IFT^20–22^, does not directly activate the motor.

### A conserved IFT54 segment binds the dynein-2 tail

We therefore searched for direct dynein-2 cofactors elsewhere in the IFT machinery. We used AlphaFold3^25^ to screen for interactions between the DHC2•LIC3 tail and each of the 16 IFT-B and six IFT-A subunits (Fig. 2A). No confident interaction was predicted with IFT-A. Instead, a strong hit was observed with IFT-B protein IFT54, which was consistently predicted to insert a short α-helix into a pocket in the DHC2 tail, with an upstream loop contacting DHC2 and the adjacent LIC3 subunit (Fig. 2B,C and Fig. S2A–C). This segment lies in a disordered region of IFT54 N-terminal to its coiled-coil domain, which partners with IFT20^26,27^. The implicated segment was unresolved in previous structures but is highly conserved^28^ (Fig. 2D). We refer to this 11-kDa region as IFT54^Seg^. Equivalent interactions were predicted between dynein-2 and IFT54 orthologs from diverse ciliated eukaryotes (Fig. S2D–G).

**Fig 2.**
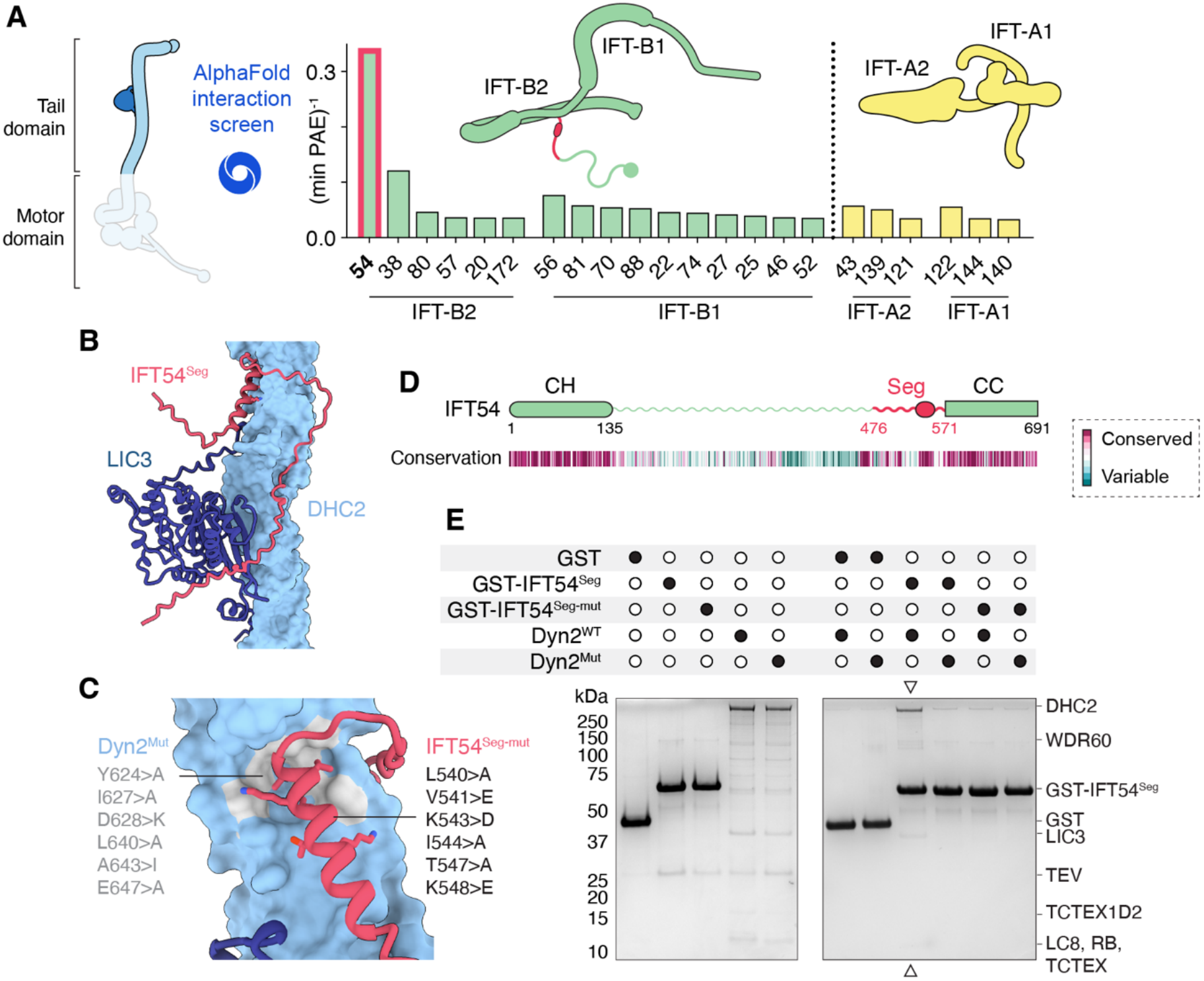
Dynein-2 binds to a previously unresolved segment of IFT-B subunit IFT54. **A)** AlphaFold3 interaction screen between DHC2•LIC3 tail and subunits of IFT-B (green bars) and IFT-A (yellow bars). Plot shows the average inverse minimum predicted aligned error (PAE) between DHC2 and each IFT subunit. IFT54 (magenta outline) exhibits a confident predicted interaction with DHC2. Inset, cartoon showing position of the interacting region of IFT54 (IFT54^Seg^) in the IFT-B complex (Fig. S2C). **B)** AlphaFold3 model of the interaction between the DHC2 tail, LIC3 and IFT54^Seg^ (Fig. S2A,B). **C)** Interface between the DHC2 tail and IFT54^Seg^ α-helix, highlighting the residues mutated on either side of the interface to disrupt this interaction (Dyn2^Mut^ and IFT54^Seg-mut^). **D)** Sequence diagram of IFT54. CH, calponin homology domain. CC, coiled-coil domain. Seg, dynein-2 interaction region (IFT54^Seg^). ConSurf conservation score for each residue is plotted below, colored according to the scale. **E)** GST pull-down with GST-IFT54^Seg^ (WT or Seg-mut) used as bait and purified dynein-2 (WT or Mut) used as prey, with GST alone serving as a negative control. Left, SDS–PAGE analysis of the input proteins. Right, pull-down fractions for the indicated bait–prey combinations. Arrowheads, specific pulldown of Dyn2^WT^ by IFT54^Seg^.

We tested the predicted interface using purified dynein-2 and GST-tagged IFT54^Seg^. Mutations were introduced into either the DHC2 pocket (Dyn2^Mut^) or the IFT54^Seg^ α-helix (IFT54^Seg-mut^) (Fig. 2C and Fig. S2A,B); neither affected protein purification (Fig. 2E). GST-IFT54^Seg^ pulled down Dyn2^WT^, whereas mutations on either side of the interface abolished binding (Fig. 2E). Thus, a direct and specific interaction between dynein-2 and IFT-B can be reconstituted through a small conserved segment of IFT54.

### IFT remodeling exposes the dynein-2 binding segment

To determine when the dynein-2•IFT54^Seg^ interaction could occur, we mapped IFT54^Seg^ onto anterograde and retrograde IFT trains. We built a near-complete model of the anterograde train by combining subtomogram averages^29,30^, single-particle structures^8,23^, and an AlphaFold3 prediction of kinesin-2^31^ (Fig. 3A): inhibited dynein-2 binds along the side of the IFT-B polymer, with IFT-A positioned above it toward the ciliary membrane. IFT54^Seg^ is buried at the bottom of the IFT-B complex near the microtubule, and its α-helix lies more than 165 Å from the DHC2 pocket. The interaction therefore cannot form during anterograde transport.

**Fig 3.**
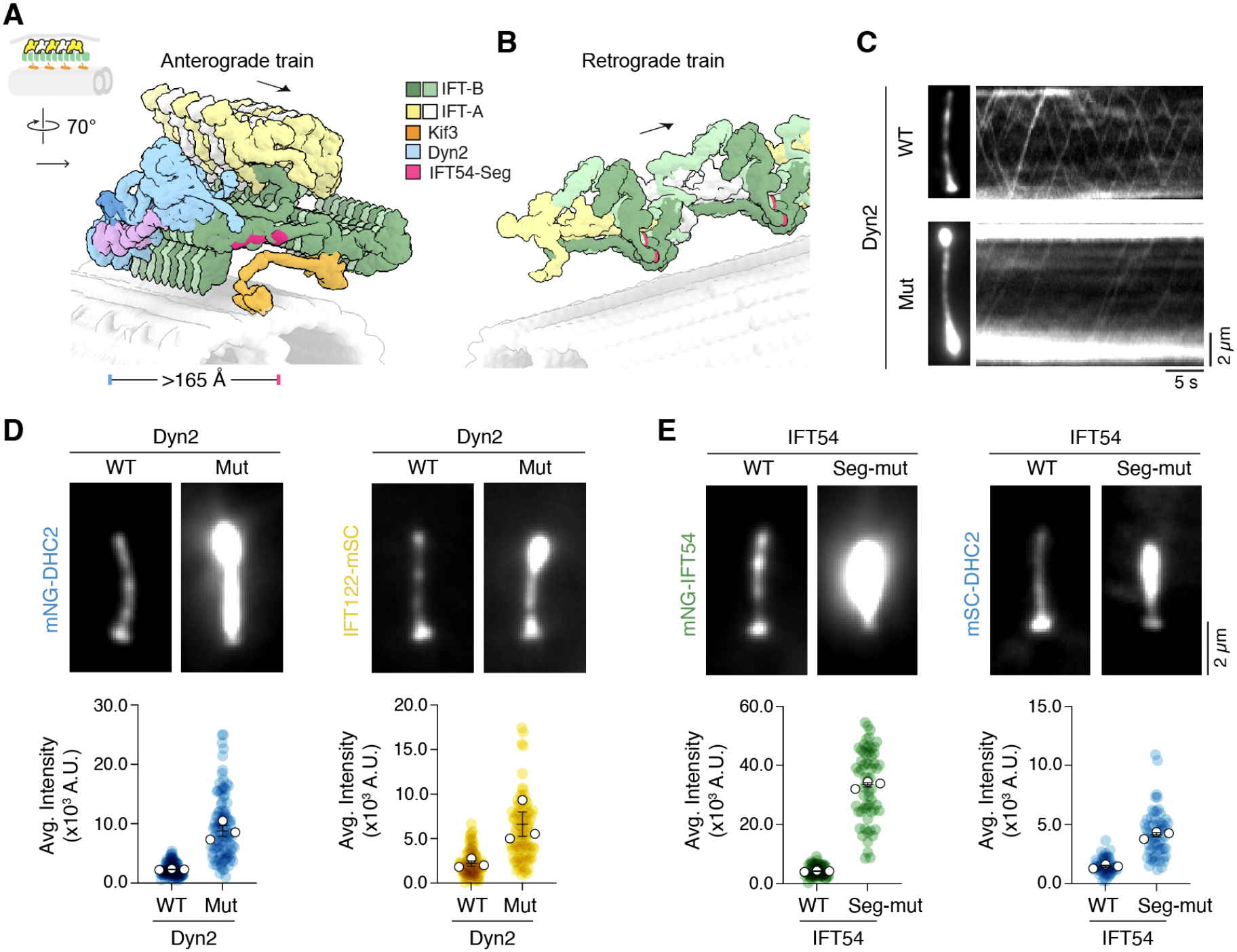
IFT54^*Seg*^ is concealed within anterograde IFT trains but exposed in and required for retrograde IFT. **A)** Structural model of the anterograde IFT train, based on EMDB-15261, -15978, -15979, -15980 and PDB-6SC2, -8BBG, and -8BD7 ^8,23,29,30^. IFT54^Seg^ (magenta) lies over 165 Å from its binding pocket on dynein-2. **B)** Structural model of the retrograde IFT train, based on PDB-8RUY and EMDB-19515 ^17^. The second symmetry-related half of the retrograde IFT train is not shown for clarity. IFT54^Seg^ is exposed at the periphery of the retrograde train. **C)** Ciliary kymographs from IMCD-3 cells expressing mNG-DHC2 (WT) or mutant deficient in IFT54^Seg^ binding (Mut). Corresponding time-averaged images shown at left. **D)** Top row, time-averaged images of mNG-DHC2 and IFT122-mScarlet (mSc) in DHC2 KO cells stably expressing either Dyn2^WT^ or Dyn2^Mut^. Bottom row, corresponding plots of average fluorescence intensity from line scans along the cilium length. Individual data points, blue and yellow circles, for mNG-DHC2 and IFT122-mSc, respectively; averages of separate experiments, white circles. Black lines, mean (±SEM). Dyn2^WT^ n = 128, 125; Dyn2^Mut^ n = 104, 104 cilia analyzed for mNG-DHC2 and IFT122-mSc respectively, three separate experiments. Unpaired two-tailed t test followed by Mann-Whitney test values, Dyn2^WT^ vs Dyn2^Mut^ p < 0.0001 for both mNG-DHC2 and IFT122-mSc (Fig. S3). **E)** Top row, time-averaged images of mNG-IFT54 and mSc-DHC2 in IFT54 KO cells stably expressing either IFT54^WT^ or IFT54^Seg-mut^. Bottom row, corresponding plots of average fluorescence intensity from line scans along the cilium length. Individual data points, green and blue circles for mNG-IFT54 and mSc-DHC2, respectively; averages of separate experiments, white circles. Black lines, mean (±SEM). IFT54^WT^ n = 56, 56; IFT54^Seg-mut^ n = 62, 61 cilia analyzed for mNG-IFT54 and mSc-DHC2 respectively, three separate experiments. Unpaired two-tailed t test followed by Mann-Whitney test values, IFT54^WT^ vs IFT54^Seg-mut^ p < 0.0001 for both mNG-IFT54 and mSc-DHC2 (Fig. S3).

In contrast, the remodeled retrograde train^17^ exposes IFT54^Seg^ on the side of the IFT-B polymer (Fig. 3B). Dynein-2 has not been resolved in retrograde subtomogram averages, plausibly because it is flexibly attached or because a DHC2 mutant was used to increase particle numbers^17^. Its position on the retrograde train has therefore remained unknown. The exposed position of IFT54^Seg^ provides a candidate site for recruiting dynein-2 for IFT turnaround.

### The dynein-2•IFT54^Seg^ interface is required for retrograde IFT

Previous studies linked IFT54 with delivery of dynein-2 to the ciliary tip: its N-terminal CH domain interacts with dynein-2 intermediate chain WDR60^18,32^, while truncation studies implicated regions within its C-terminal domain in anterograde dynein-2 transport^24,28^. These studies did not identify the DHC2•IFT54^Seg^ interface described here. To determine the cellular function of this newly defined contact, we introduced mutations on either side of the interface in IMCD-3 cells, a mouse kidney-derived cell line that forms primary cilia in culture. Dyn2^Mut^ or IFT54^Seg-mut^ was stably expressed in the corresponding CRISPR/Cas9 knockout background. The mutant proteins were expressed at levels similar to their WT counterparts (Fig. S3D,H). We monitored dynein-2 (DHC2), IFT-A (IFT122), and IFT-B (IFT54). In cells expressing Dyn2^WT^, dynein-2 was distributed along the cilium (Fig. 3D). Dyn2^Mut^ caused massive accumulation of dynein-2 and IFT-A within cilia (Fig. 3D and Fig. S3A,B), indicating that dynein-2 and IFT-A could still enter the cilium but could not return to the cell body. Similarly, IFT54^Seg-mut^ caused massive accumulation of dynein-2 and IFT-B (Fig. 3E and Fig. S3E,F). Mean ciliary length was little affected in either condition (Fig. S3C,G), consistent with continued anterograde IFT.

Live-cell TIRF imaging directly identified the affected transport step (Fig. 3C). In cells expressing Dyn2^WT^, dynein-2 moved in both directions between the ciliary base and tip. Disrupting IFT54^Seg^ binding did not prevent anterograde transport of Dyn2^Mut^ to the tip, but retrograde runs were undetectable. Thus, the dynein-2•IFT54^Seg^ interface is specifically required for retrograde IFT.

### IFT54^Seg^ functions as a flexible and modular tether

Each side of the retrograde IFT train exposes two parallel copies of IFT54^Seg^ (Fig. 3B), raising the possibility that they rigidly template the two dynein-2 heavy chains in a side-by-side arrangement, akin to how dynactin activates dynein-1^13^. Conversely, the absence of resolved dynein-2 density on retrograde trains argues against a rigid attachment^17^. To distinguish between these possibilities, we inserted disordered, flexible “leashes” of varying length between IFT54^Seg^ and the C-terminal IFT54 coiled coil anchored in the train (Fig. 4A). Whereas mutation of the IFT54^Seg^ α-helix caused strong accumulation of IFT material within cilia, IFT54^Seg^ retained function when attached to the IFT train by an additional 5, 10, or 40 disordered amino acids (Fig. 4B). IFT54^Seg^ therefore does not need to be rigidly linked to the train to operate.

**Fig 4.**
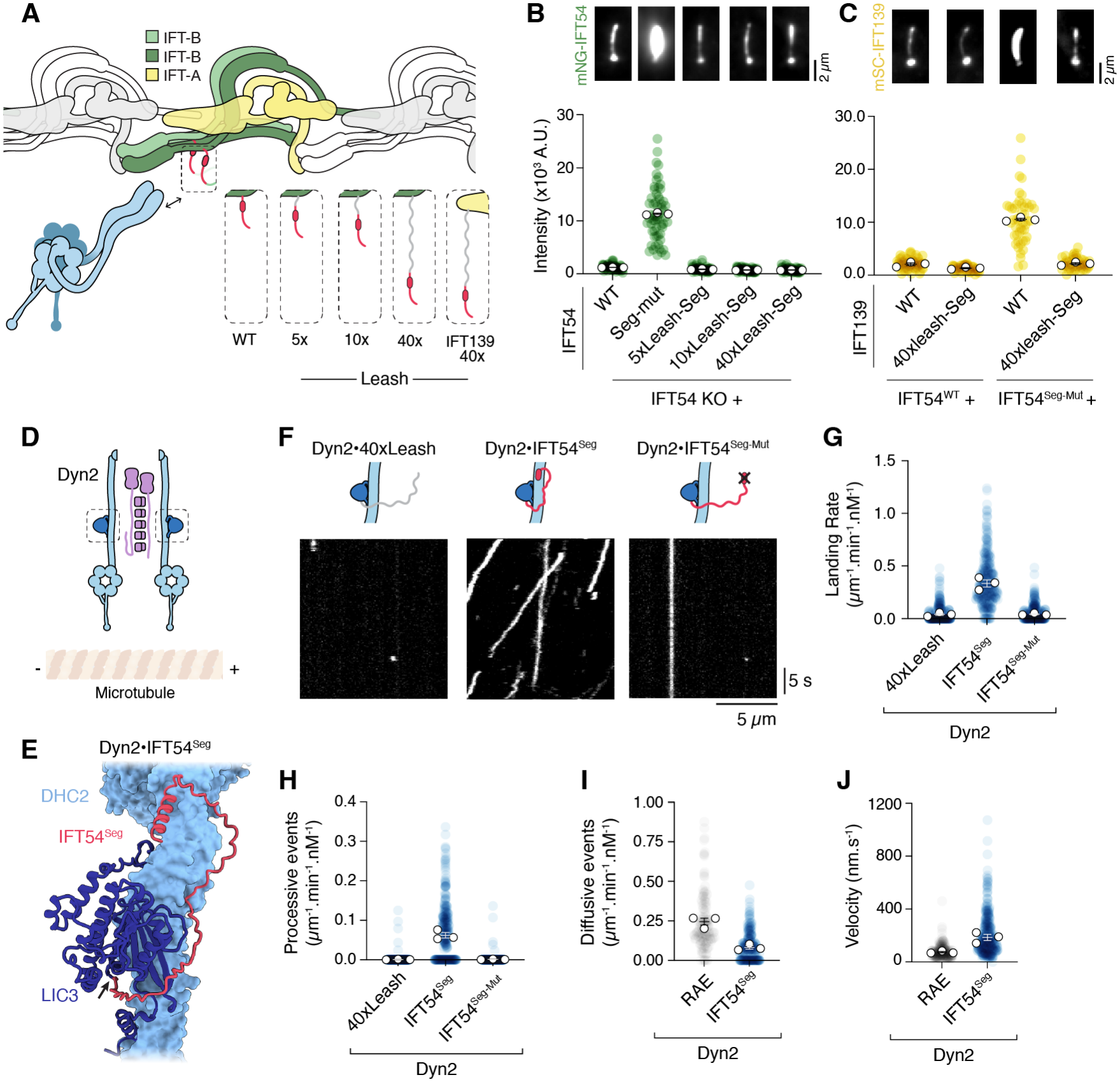
IFT54^*Seg*^ is modular and sufficient for dynein-2 activation. **A)** Top, schematic of the retrograde IFT train highlighting the two copies of IFT54^Seg^ (magenta) positioned side by side at the train periphery. Bottom, schematic of the IFT54^Seg^ “leash” constructs, in which flexible linkers of 5, 10, or 40 amino acids were added C-terminal to both copies of IFT54^Seg^. Bottom right, separate construct in which IFT54^Seg^ was added to the IFT-A subunit IFT139 via a 40-residue flexible linker. **B)** Top: Time-averaged images of mNG-IFT54 in IFT54 KO cells stably expressing IFT54^WT^, IFT54^Seg-mut^, IFT54^5xLeash-Seg^, IFT54^10xLeash-Seg^ and IFT54^40xLeash-Seg^ (Fig. S4). Bottom: Plots of average fluorescence intensity from line scans along the cilium length of the indicated cell lines. Individual data points, green circles; averages of separate experiments, white circles. Black lines, mean (±SEM). IFT54^WT^ n = 66; IFT54^Seg-mut^ n = 60; IFT54^5xLeash-Seg^ n = 78; IFT54^10xLeash-Seg^ n = 72; IFT54^40xLeash-Seg^ n = 73 cilia analyzed, three separate experiments. One-way ANOVA followed by Kruskal-Wallis test values, IFT54^Seg-mut^ vs WT, IFT54^5xLeash-Seg^, IFT54^10xLeash-Seg^, IFT54^40xLeash-Seg^ p < 0.0001. **C)** Top: Time-averaged images of mSc-IFT139 (WT and 40xLeash-Seg fusion) in IFT54 KO cells stably expressing either IFT54^WT^ or IFT54^Seg-mut^. Below: Plots of average fluorescence intensity from line scans along the cilium length of the indicated cell lines. Individual data points, yellow circles; averages of separate experiments, white circles. Black lines, mean (±SEM). IFT54^WT^ n = 68, 57; IFT54^Seg-mut^ n = 48, 55 cilia analyzed for mSc-IFT139^WT^ and mSc-IFT139^40xLeash-Seg^ respectively, three separate experiments. One-way ANOVA test values, IFT54^WT^+IFT139^WT^ vs IFT54^Seg-mut^+IFT139^WT^ p < 0.0001, IFT54^WT^+IFT139^WT^ vs IFT54^WT^+IFT139^40xLeash-Seg^, IFT54^Seg-mut^+IFT139^40xLeash-Seg^ p > 0.05. **D)** Diagram of the dynein-2 complex and single-molecule TIRF assay. Microtubules were immobilized on coverslips and TMR-labeled Dyn2 was introduced in the presence of ATP. Dashed boxes, LIC3 subunit to which three C-terminal fusions were generated: IFT54^Seg^, IFT54^Seg-mut^ and an unrelated polypeptide (40xLeash) (Fig. S5). **E)** AlphaFold3 model of the Dyn2·IFT54^Seg^ fusion construct. Arrow, junction between the C-terminus of LIC3 and N-terminus of IFT54^Seg^. **F)** Kymographs showing the microtubule-based motility of the indicated TMR-labeled Dyn2 constructs. **G)** Microtubule landing rate of Dyn2·40xLeash, Dyn2·IFT54^Seg^ and Dyn2·IFT54^Seg-mut^. Average values per microtubule, blue circles; averages from each replicate, white circles. White lines, mean (±SEM). Dyn2·40xLeash n = 359 microtubules, Dyn2·IFT54^Seg^ n = 334 microtubules, Dyn2·IFT54^Seg-mut^ n = 344 microtubules, three technical replicates. One-way ANOVA followed by Kruskal-Wallis test values, Dyn2·40xLeash vs Dyn2·IFT54^Seg^ p < 0.0001, Dyn2·40xLeash vs Dyn2·IFT54^Seg-mut^ p > 0.05. **H)**Number of processive events of Dyn2·40xLeash, Dyn2·IFT54^Seg^ and Dyn2·IFT54^Seg-mut^. Average values per microtubule, blue circles; averages from each replicate, white circles. White lines, mean (±SEM). Dyn2·40xLeash n = 359 microtubules, Dyn2·IFT54^Seg^ n = 334 microtubules, Dyn2·IFT54^Seg-mut^ n = 344 microtubules, three technical replicates. One-way ANOVA followed by Kruskal-Wallis test values, Dyn2·40xLeash vs Dyn2·IFT54^Seg^ p < 0.0001, Dyn2·40xLeash vs Dyn2·IFT54^Seg-mut^ p > 0.05. **I)** Number of diffusive events of Dyn2·IFT54^Seg^ vs RAE dynein-2 complexes. Average values per microtubule, gray circles for RAE Dyn2 and blue circles for Dyn2·IFT54^Seg^; averages from each replicate, white circles. Black and white lines, mean (±SEM). Dyn2·IFT54^Seg^ n = 283 microtubules, RAE n = 143 microtubules, three technical replicates. Unpaired two-tailed t test followed by Mann-Whitney test values, Dyn2·IFT54^Seg^ vs RAE p < 0.0001. **J)**Velocity of Dyn2·IFT54^Seg^ vs RAE dynein-2 particles. Individual data points, gray circles for RAE Dyn2 and blue circles for Dyn2·IFT54^Seg^; averages from each replicate, white circles. Black and white lines, mean (±SEM). Dyn2·IFT54^Seg^ n = 380 particles, RAE n = 303 particles, three technical replicates. Unpaired two-tailed t test followed by Mann-Whitney test values, Dyn2·IFT54^Seg^ vs RAE p < 0.0001.

A flexible-tether model further predicts that IFT54^Seg^ should function from another position within the train. To test this, we fused IFT54^Seg^ to the N terminus of the IFT-A subunit IFT139 (Fig. 4A). Expression of IFT139^WT^ or the IFT139•IFT54^Seg^ chimera did not perturb ciliogenesis in control cells (Fig. 4C and Fig. S4B). Notably, in cells carrying IFT54^Seg-mut^, the chimera rescued the accumulation of IFT trains, whereas IFT139^WT^ did not (Fig. 4C). Thus, IFT54^Seg^ is a positionally flexible activation module rather than a rigid motor template.

### An 11-kDa segment of IFT54 activates dynein-2

We next tested whether this 11-kDa segment is sufficient to activate purified dynein-2 in a single-molecule TIRF assay (Fig. 4D). To circumvent dynein-2 and IFT54^Seg^ tending to dissociate at the low nanomolar concentrations required for single-molecule TIRF, we exploited the fact that the C-terminus of LIC3 lies near the IFT54^Seg^ binding site, enabling us to fuse them in the same polypeptide and thereby tether IFT54^Seg^ at high local concentration (Dyn2•IFT54^Seg^) (Fig. 4E). An inducible dimerizer (AP20187)^33^ was included to limit dissociation of the dynein-2 complex; equivalent assays without inducible dimerizer are shown in Fig. S5. Control constructs contained LIC3 fused to either an unrelated polypeptide (40xleash) or IFT54^Seg^ with mutations in the α-helix (IFT54^Seg-mut^) (Fig. 4F).

IFT54^Seg^ increased microtubule landing and activated processive movement of dynein-2 (Fig. 4G,H and Movie S1). In contrast, the unrelated fusion did not alter dynein-2 motility, which remained strongly autoinhibited (Fig. 4F). Activated Dyn2•IFT54^Seg^ moved at 185.3 ± 23.3 nm s^-1^ and had a run length of 4.05 ± 0.09 µm (95% confidence interval) (Fig. 4J and Fig. S5B).

Activation by IFT54^Seg^ exceeded that produced by the RAE substitutions: velocity increased 2.5-fold, run length increased twofold, and diffusive events decreased threefold (Fig. 4I,J and Fig. S5B). Similar motility was observed without inducible dimerizer, although events were slightly less frequent, consistent with dissociation of a fraction of dynein-2 complexes at low concentration (Fig. S5D–H).

Activation strictly required insertion of the IFT54^Seg^ α-helix into the DHC2 pocket, because mutations that disrupted this interaction abolished processive motility (Fig. 4F). Thus, an 11-kDa segment of IFT54 is sufficient to activate processive dynein-2 motility. This compact activating element contrasts with the large machinery required to activate cytoplasmic dynein-1, in which the motor assembles with the megadalton-sized dynactin complex and a cargo adaptor.

### IFT54^Seg^ straightens the dynein-2 tail and opens its motor domains

To determine how this compact activator switches on dynein-2, we examined Dyn2•IFT54^Seg^ by single-particle EM. IFT54^Seg^ increased the fraction of particles with open rather than stacked motor domains (Fig. 5A,B and Fig. S6A). Because IFT54^Seg^ binds more than 200 Å from the motor domains, this effect must be allosteric.

**Fig 5.**
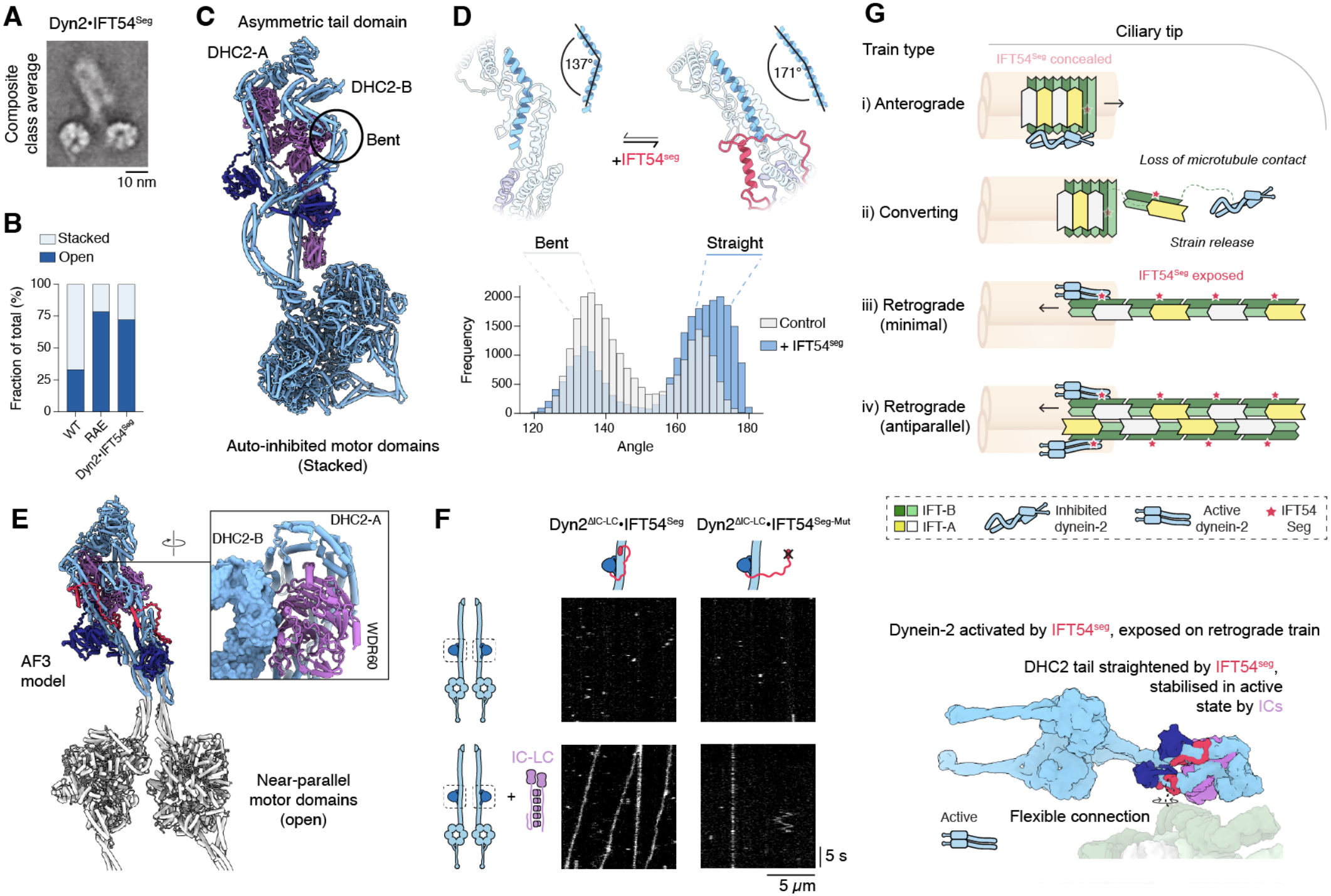
IFT54^*Seg*^ straightens the dynein-2 tail and the IC•LC subcomplex stabilizes the motile state. **A)** Composite EM class average of the Dyn2·IFT54^Seg^ complex (Fig. S6A). **B)** Fraction of stacked vs open dynein-2 motor domains for Dyn2^WT^, Dyn2^RAE^ and Dyn2·IFT54^Seg^. WT n = 303 particles; RAE n = 348 particles; Dyn2·IFT54^Seg^ n = 439 particles. **C)** Cryo-EM structure of autoinhibited dynein-2 in cylinder representation (PDB 6SC2) ^8^. One heavy chain (DHC2-A) is in a straight configuration while the other (DHC2-B) is bent at a hinge (circled). **D)** All-atom molecular dynamics simulations of DHC2•LIC3 tail in the absence or presence of IFT54^Seg^. Top, representative conformations of the DHC2 tail in each condition. Insets, the angle of the α-helix at the hinge site. Bottom, distribution of hinge angles in each condition over three separate trajectories (1.23 µs total simulation time per condition) (Fig. S6). **E)** AlphaFold3 model of two DHC2 tail domains (light blue) bound to IFT54^Seg^ (magenta) in complex with LIC3 (dark blue) and the intermediate chains WDR60 and WDR34 (purple). Both DHC2 tails adopt a straight conformation, stabilized by the IC•LC subcomplex. Inset, WDR60 is sandwiched between the two copies of DHC2 (shown in different representations for distinction). Docking the structure of the dynein-2 motor domain (white) (PDB 6RLA) ^8^ to each copy of DHC2 illustrates the near-parallel arrangement (Fig. S7). **F)** Kymographs of TMR-labeled Dyn2^ΔIC-LC^•IFT54^Seg^ and Dyn2^ΔIC-LC^•IFT54^Seg-mut^ on microtubules with (top) or without (bottom) addition of the IC•LC subcomplex (5-fold molar excess). **G)** Schematic model shown looking down on an IFT train moving on the ciliary axoneme. Anterograde trains driven by kinesin-2 carry dynein-2 as inhibited cargo toward the tip. Loss of microtubule contact triggers strain release between IFT complexes, breaking the IFT-B periodicity required for multivalent binding of inhibited dynein-2 and promoting its release. The anterograde to retrograde train conversion exposes the previously buried IFT54^Seg^ at the periphery of the retrograde train, where it binds dynein-2 and promotes its activation (enlargement below). A minimal single filament of a retrograde IFT train would be sufficient for activation. In double retrograde trains containing two antiparallel filaments, the flexible connection between IFT54^Seg^ and the train allows dynein-2 on both sides of the train to align with the microtubule.

The cryo-EM structure of autoinhibited dynein-2 provides a clue to this mechanism^8^. One DHC2 tail is straight, whereas the other is bent at a hinge N-terminal to the LIC3 binding site (Fig. 5C). Three-dimensional variability analysis of the cryo-EM data showed greater conformational heterogeneity in the bent tail (Movie S2), suggesting its hinge can access alternative states. The IFT54^Seg^ binding site lies directly beside this hinge.

We examined the effect of IFT54^Seg^ binding using unbiased all-atom molecular dynamics simulations. Across three trajectories totaling 1.23 µs, the DHC2•LIC3 tail alone occasionally sampled straighter conformations but favored a bent state with a hinge angle of 137° (Fig. 5D and Fig. S6B). The metastable bent and straight states observed in the simulations matched the two DHC2 conformations in the autoinhibited cryo-EM structure (Fig. S6C).

In all three trajectories containing IFT54^Seg^, the DHC2 tail straightened within 250 ns and formed a near-straight α-helix at the hinge, with an angle of 171° (Fig. 5D and Fig. S6C and Movie S3). The isolated IFT54^Seg^ α-helix similarly stabilized the straight state when its flanking loops were removed (Fig. S6D,E), and whether the starting state was bent or straight (Fig. S6F–H). These simulations support a model in which IFT54^Seg^ binds a pre-existing hinge and stabilizes the straight tail state, forcing apart the autoinhibited motor domains in agreement with the EM data (Fig. 5A).

### Dynein-2 intermediate and light chains stabilize the active conformation

In addition to DHC2 and LIC3, the dynein-2 tail contains the intermediate chains WDR60 and WDR34 and their associated light chains, which form an IC•LC subcomplex. These subunits promote dynein-2 entry into cilia^18,34^, but their contribution to motor activation is unknown. An AlphaFold3 model of the dynein-2 tail bound to IFT54^Seg^ places the two DHC2 chains in a straight, near-parallel configuration stabilized by the IC•LC subcomplex (Fig. 5E). In this model, the WDR60 β-propeller is sandwiched between the DHC2 tails, and docking of the motor domains produces an arrangement compatible with movement (Fig. 5E).

We tested this prediction in the reconstituted system. Removing the IC•LC subcomplex abolished activation by IFT54^Seg^ even when dynein-2 was stabilized with inducible dimerizer (Fig. 5F). Addition of purified IC•LC in *trans* restored motility, and activation still required an intact IFT54^Seg^ α-helix (Fig. 5F). Thus, IFT54^Seg^ provides a compact allosteric trigger, while the IC•LC subcomplex stabilizes dynein-2 in its conformation for retrograde motility, independent of an external template.

## Discussion

IFT turnaround exemplifies a problem in bidirectional transport: a motor carried as inactive cargo must become active at the right place and time. Our findings reveal a directional switch encoded in IFT train architecture. Remodeling at the ciliary tip exposes a conserved 11-kDa segment of IFT54, allowing it to engage dynein-2 and, together with the IC•LC subcomplex, stabilize the motile conformation. Thus, the train contains a cryptic motor activator that becomes available as its architecture changes.

The compactness of this mechanism distinguishes dynein-2 from cytoplasmic dynein-1. Dynein-1 assembles with an activating cargo adaptor on the megadalton-sized dynactin scaffold^10,11^, which templates its heavy chains for processive movement^12^. Dynein-2 instead uses a small segment of its transport machinery as an allosteric trigger, with its own IC•LC subcomplex stabilizing the motile state; no external rigid template is required. In dynein-1, the heavy-chain pocket is occupied by a C-terminal α-helix of its light-intermediate chain (LIC1/2)^35^. The different path followed by LIC3 leaves this surface available in dynein-2 (Fig. S8), suggesting how direct regulation by IFT may have evolved.

The source of the activating segment recasts the roles of the IFT complexes. IFT-A has often been proposed as a candidate dynein-2 activator, yet the direct trigger resides in IFT-B. IFT-A may instead create the architecture for activation by stabilizing paired IFT-B protomers in the retrograde train, thereby supporting a stable bivalent engagement with the dimeric motor. This would help explain why individual IFT-B protomers in the cytoplasm do not activate dynein-2, and why unstacking dynein-2 in *C. elegans* IFT-A mutants permits slow retrograde motility of the motor while IFT-B is left behind^36^.

IFT54^Seg^ is exposed in the retrograde IFT train. We favor a mechanically gated model for train conversion, in which the anterograde train is held in a strained geometry by its simultaneous contacts with the axonemal microtubule and ciliary membrane (Fig. 5G). When the train runs off the microtubule plus end, loss of the track contact could allow IFT-A and IFT-B to relax into the retrograde conformation^16,37,38^. This transition would both dismantle the multivalent binding site for inhibited dynein-2^8,17^ and expose IFT54^Seg^. The tip-localized kinase ICK ^39,40^ could promote train conversion through phosphorylation, providing an upstream layer of control over exposure of the activator. This model separates the activating signal from the factors that control its accessibility: IFT54^Seg^ acts directly on dynein-2, whereas other train components and tip signals govern when it can engage. Additional weak train contacts may stabilize motor attachment, but IFT54^Seg^ provides the core activating interaction.

The resolved retrograde train architecture comprises two antiparallel filaments, meaning a rigidly oriented motor array would place motors in opposing orientations^17^. IFT54^Seg^, a compact, modular activator on a flexible tether, offers a solution to this problem by allowing dynein-2 on either side of the train to self-align with the microtubule and contribute to retrograde movement (Fig. 5G). Our findings further predict that a single retrograde filament should be sufficient to activate dynein-2, even if such minimal trains fall below the size detection threshold of current *in situ* analyses. By controlling access to a compact dynein-2 activator, IFT-train remodeling couples motor activation to reversal of the transport machinery.

## Methods

### Sf9 insect cell culture

*Spodoptera frugiperda* Sf9 cells (Thermo Fisher Scientific) were cultured in Sf-900^TM^ II SFM medium (Gibco) at 27 °C. Cultures were maintained at 1–3×10^6^ cells/ml in flasks with shaking at 100 rpm.

### IMCD-3 cell culture

IMCD-3-FlpIn cells (gift from Peter K. Jackson)^41^ were cultured in DMEM/F-12 media (Gibco) supplemented with 10% Fetal Bovine Serum (FBS) and 100 U/mL penicillin-streptomycin (Gibco) at 37 °C under 5% CO_2_. Cells were incubated in serum-free medium for 24 h to induce ciliogenesis.

### Constructs for protein purification

Constructs were generated by amplifying DNAs with Q5^®^ DNA polymerase (NEB) using primers with complementary overhangs, followed by gel purification and assembly with HiFi^®^ Assembly Master Mix (NEB). Mutations were introduced using mutagenic primers or gBlocks^TM^ (IDT) and verified by whole plasmid nanopore sequencing. The following constructs were used for insect cell expression:

Dynein-2 holoenzyme expression constructs were derived from the previously described construct^8^ in the pACEBac1 vector (Geneva Biotech) encoding all eight dynein-2 subunits (Dyn2). DHC2 carried an N-terminal His_8_-ZZ tag followed by a Tobacco Etch Virus (TEV) protease cleavage site and a SNAP_f_ tag. WDR34 contained a C-terminal Strep-tag^®^II. To facilitate subsequent cloning, two separate plasmids encoding the DHC2-LIC3 and IC-LC subcomplexes were generated. Modifications to DHC2 and LIC3 were introduced into the minimal DHC2-LIC3 plasmid. The remaining intermediate and light chain components were subsequently restored by restriction enzyme-mediated excision and ligation, or the two plasmids were used directly for co-expression, as indicated below. A DHC2 construct with point mutations to disrupt the dynein-2 motor-motor interface between the linker and AAA4 domains (D1406R, Q1407A, R1410E) was generated using mutagenic primers (RAE Dyn2). A second DHC2 construct, carrying mutations designed to disrupt IFT54^Seg^ binding (Y624A, I627A, D628K, L640A, A643I, E647A) was made using a gBlock^TM^ (Dyn2^Mut^). A LIC3 construct in which the IFT54^Seg^ sequence (residues 476-555) was fused to its C-terminus, followed by a 9xGS (glycine-serine) linker and an inducible dimerization domain (FKBP^F36V^)^42^, was generated by overlap-extension PCR and subsequently inserted into the digested DHC2-LIC3 plasmid (Dyn2•IFT54^Seg^; Dyn2^ΔIC-LC^•IFT54^Seg^). Dyn2•IFT54^Seg-mut^ with mutations in IFT54^Seg^ to disrupt DHC2 binding (L540A, V541E, K543D, I544A, T547A, K548E), was generated using the same approach. Dyn2•40×Leash was generated by fusing a 40-residue flexible linker (2xASGAGGSEGGGSEGGTSGAT)^43^ to the C-terminus of LIC3, followed by FKBP^F36V^, using overlap-extension PCR.

The dynein-2 motor domain constructs (Dyn2_motor_ and GST-Dyn2_motor_) used for single-molecule track intensity calibration were as described^7^: the DHC2 motor domain (residues 1091-4308) was in a pFastBac vector (Thermo Fisher Scientific) with an N-terminal His_8_-ZZ tag, followed by a TEV site and a SNAP_f_ tag. The GST-Dyn2_motor_ construct additionally contained a glutathione S-transferase (GST) tag downstream of the SNAP_f_ tag.

The pACEBac1 constructs used for IFT-A complex reconstitution were as described^23^: IFT139 carried an N-terminal His_8_-ZZ tag, TEV site and SNAP_f_ tag. IFT144 with a C-terminal TEV site and FLAG tag was expressed in the same plasmid as IFT140 with a C-terminal TEV site and Strep-tag^®^II. Untagged IFT43 and IFT122 were used for co-expression with IFT121 carrying an N-terminal His_8_-ZZ tag followed by a TEV site.

The GST constructs used for pulldown assays were generated by fusing either IFT54^Seg^ or IFT54^Seg-mut^ to the C-terminus of GST in a pFastBac vector. GST carried an N-terminal His_8_-ZZ tag, followed by a TEV cleavage site and a SNAP_f_ tag.

### Protein expression and purification

All protein constructs were expressed in Sf9 cells using the baculovirus system as previously described^8^, with minor modifications. The percentage V_1_ virus used in each expression is stated below. Cultures were incubated for 3 days postinfection, then harvested by centrifugation at 859 g for 30 min at 4 °C. Cell pellets were washed in 20 mL 1x PBS (Gibco) per 250 mL culture, then centrifuged at 859 g for 10 min before flash-freezing in liquid nitrogen. Pellets were either thawed immediately for purification or stored at –80 °C. Purifications were performed at 4 °C. Purified protein concentration was determined using a Bradford assay (BioRad), while protein expression and purity were assessed by SDS-PAGE using 4–12% Bis-Tris gels (Thermo Fisher Scientific), followed by ReadyBlue™ staining (Sigma-Aldrich).

#### Dynein-2 holoenzyme

In a typical preparation, V_1_ baculovirus expressing Dyn2 (^ZZ-TEV-SNAP^DHC2) was added to 2–4 L Sf9 cell culture at a ratio of 1% [v/v]. Cells were incubated for 3 days then harvested and frozen as above. Alternatively, separate V_1_ baculoviruses expressing DHC2-LIC3 and IC-LC were used for co-infection at a ratio of 1% and 1% [v/v]. Expression and purification yield and purity were similar for both approaches. Purification followed the protocol previously described^8^: Frozen Sf9 cell pellets were resuspended in lysis buffer (50 mM HEPES pH 7.5, 100 mM KCl, 150 mM K-acetate, 2 mM Mg-acetate, 1 mM EGTA, 1 mM DTT, 0.2 mM ATP, 1 mM PMSF, 10% glycerol, and Roche cOmplete EDTA-free Protease Inhibitor Cocktail) and passed 15–20 times through a pre-cooled Dounce homogenizer with a tight clearance pestle. Lysates were clarified by ultracentrifugation at 360,562 g for 45 min in a Type 70 Ti rotor (Beckman Coulter). Supernatants were incubated for 1.5 h with 5–10 mL (depending on 2 L or 4 L culture volume used for expression) IgG Sepharose 6 Fast Flow resin (Cytiva) pre-washed with wash buffer (lysis buffer without PMSF and protease inhibitors). The resin was then transferred to a glass column and washed with 2 x 50 mL lysis buffer and 1 x 25 mL TEV buffer (as lysis buffer, lacking KCl). Proteins were cleaved from the resin at 4 °C overnight with 400 µg TEV protease, eluted via column separation, and concentrated using Amicon Ultra filters (100 kDa cutoff) to ∼1.4 mg/mL (∼1 µM). Aliquots (50 µL) were flash-frozen in liquid nitrogen and stored at −80 °C. Before use, proteins were thawed and ultracentrifuged at 386,400 g for 10 min in a TLA 100 rotor to remove any aggregates, and purified on a Superose 6 Increase 3.2/300 column (ÄKTA go^TM^ system, Cytiva) pre-equilibrated with size-exclusion chromatography (SEC) buffer (50 mM Tris pH 7.5, 150 mM K-acetate, 2 mM Mg-acetate, 1 mM EGTA, 1 mM DTT), supplemented with 0.2 mM ATP. Fractions (50 µL) were analyzed by SDS-PAGE (4–12% Tris-Bis gels stained with ReadyBlue) and protein concentration assessed by Bradford (BioRad). SNAP_f_-tagged DHC2 was labeled in 100 µL reactions with a 3x molar excess of SNAP_f_-Cell TMR-Star (NEB), incubated on ice for 1–1.5 h, and purified by SEC as described to remove excess ligand.

#### Dyn2^ΔIC-LC^•IFT54^Seg/Seg-mut^

V_1_ baculovirus expressing ^ZZ-TEV-SNAP^DHC2-LIC3•IFT54^Seg/Seg-mut^ was added to 1 L Sf9 cell culture at a ratio of 1% [v/v]. Cells were incubated for 3 days then harvested and frozen as above. Purification was performed as described for the dynein-2 complex, with buffer volumes and the amount of IgG resin and TEV protease proportionally reduced to the 1 L culture volume. Eluted protein was concentrated using Amicon Ultra filters (100 kDa cutoff) to ∼1 mg/mL (∼1.7 µM). SNAP_f_-Cell TMR-Star labeling was carried out similarly, followed by purification by SEC.

#### IC-LC subcomplex

V_1_ baculovirus expressing IC-LC (WDR34^StrepII^) was added to 1 L Sf9 cell culture at a ratio of 1% [v/v]. Cells were incubated for 3 days then harvested and frozen as above. Frozen Sf9 cell pellets were resuspended in lysis buffer and passed 15 times through a pre-cooled Dounce homogenizer with a tight clearance pestle. Lysates were clarified by ultracentrifugation at 183,960 g for 30 min in a Type 70 Ti rotor (Beckman Coulter). The supernatant was passed through a gravity flow column with 2 mL bed volume of Strep-Tactin^®^XT 4Flow resin (IBA) that had been previously equilibrated in wash buffer. The protein-bound resin was washed with 2 x 10 mL of lysis buffer, followed by 1 x 5 mL of TEV buffer. Finally, the protein was eluted in a series of 1 mL fractions with TEV buffer supplemented with 50 µM biotin (IBA), with 5 min incubation between each elution. Eluted fractions containing the protein were then pooled and concentrated using Amicon Ultra filters (100 kDa cutoff) to ∼1.2 mg/mL (∼5 µM). Aliquots (50 µL) were flash-frozen in liquid nitrogen and stored at –80 °C.

#### Dyn2_motor_ and GST-Dyn2_motor_

V_1_ baculovirus expressing ^ZZ-TEV-SNAP^DHC2_motor_ or ^ZZ-TEV-SNAP^GST-DHC2_motor_ was added to 250 mL Sf9 cell culture at a ratio of 1% [v/v]. Cells were incubated for 3 days then harvested and frozen as above. Purification was performed as described for the dynein-2 holoenzyme, with buffer volumes and the amount of IgG resin and TEV protease adjusted for the 250 mL culture volume. SNAP_f_-Cell TMR-Star labeling of DHC2 was carried out similarly, followed by purification by SEC.

#### IFT144•IFT140 subcomplex

V_1_ baculovirus expressing IFT144^FLAG^•IFT140^StrepII^ was added to 500 mL Sf9 cell culture at a ratio of 1% [v/v]. Cells were incubated for 3 days then harvested and frozen as above. Frozen Sf9 cell pellets were resuspended in buffer A (30 mM HEPES pH 7.5, 150 mM KCl, 1 mM EGTA, 1 mM DTT, 1 mM PMSF, 10% glycerol, and Roche cOmplete EDTA-free Protease Inhibitor Cocktail) and passed 10 times through a pre-cooled Dounce homogenizer with a tight clearance pestle. Lysates were clarified by ultracentrifugation at 183,960 g for 30 min in a Type 70 Ti rotor (Beckman Coulter). The supernatant was passed through a gravity flow column with 1 mL bed volume of Strep-Tactin^®^XT 4Flow resin (IBA) that had been previously equilibrated in Buffer A lacking PMSF and protease inhibitors. The protein-bound resin was washed with 2 x 10 mL of Buffer A, followed by 1 x 5 mL of Buffer B (50 mM Tris pH 7.5, 150 mM K-acetate, 2 mM Mg-acetate, 1 mM EGTA, 10% glycerol, 1 mM DTT). Finally, the protein was eluted in a series of 1 mL fractions with Buffer B supplemented with 50 µM biotin (IBA), with 5 min incubation between each elution. A typical yield was 1 mL of IFT144^FLAG^•IFT140^StrepII^ subcomplex at a concentration of 0.32 mg/mL (1.0 µM). Aliquots of 100 µL were flash-frozen in liquid nitrogen and stored at –80 °C.

#### IFT121•IFT122•IFT43 subcomplex

V_1_ baculoviruses expressing ^ZZ-TEV^IFT121, IFT122 and IFT43 were added to a 1.5 L Sf9 cell culture at a ratio of 0.75%, 3% and 0.5% [v/v] respectively. Cells were incubated for 3 days then harvested and frozen as above. Frozen Sf9 cell pellets were resuspended in buffer A and passed 15 times through a pre-cooled Dounce homogenizer with a tight clearance pestle, before clarifying by ultracentrifugation at 183,960 g for 30 min in a Type 70 Ti rotor. Supernatant was incubated for 1 h with 0.5 mL IgG Sepharose 6 Fast Flow resin (Cytiva) pre-washed with buffer A without PMSF and protease inhibitors. The resin was then transferred to a pre-cooled 20 mL gravity flow column and washed with 2 x 10 mL buffer A and 1 x 5 mL buffer B. Protein-bound resin was re-suspended in 0.5 mL buffer B and transferred to a 2 mL microcentrifuge tube for overnight cleavage with 100 µg of TEV protease. After incubation, the resin was re-applied to a pre-cooled empty column and the cleaved protein was allowed to flow through and collected. Aliquots of 50 µL were flash frozen in liquid nitrogen and stored at –80 °C. A typical yield was 0.5 mL of IFT121•IFT122•IFT43 subcomplex at a concentration of 0.62 mg/mL (∼2 µM).

#### IFT139

V_1_ baculovirus expressing ^ZZ-SNAP^IFT139 was added to 250 mL Sf9 culture at a ratio of 1% [v/v]. Cells were incubated for 3 days, then harvested and frozen as above. Purification was performed as described for IFT121•IFT122•IFT43, except that 1 mL of IgG beads was used and elution was carried out in a final volume of 1 mL. Final IFT139 concentration after TEV cleavage was 0.62 mg/mL (∼4 µM). Aliquots of 50 µL were flash-frozen in liquid nitrogen and stored at –80 °C.

#### GST-pulldown constructs

V_1_ baculovirus expressing ^ZZ-TEV-SNAP^GST, ^ZZ-TEV-SNAP^GST-IFT54^Seg^ or ^ZZ-TEV-SNAP^GST-IFT54^Seg-mut^ was added to 100 mL Sf9 insect cell culture at a ratio of 1% [v/v]. Cells were incubated for 3 days then harvested and frozen as above. Purification was performed as described for IFT121•IFT122•IFT43, with buffer volumes and the amount of IgG resin (0.5 mL) and TEV protease (50 µg) adjusted for the 100 mL culture volume. Final concentrations after TEV cleavage ranged from ∼1.5 mg/mL for GST alone (∼17 µM) to 0.5 mg/mL for GST•IFT54^Seg^ and GST•IFT54^Seg-mut^ (∼4 µM).

### Reconstitution of the IFT-A complex

The IFT-A complex was reconstituted as described^23^: Purified IFT144•IFT140, IFT121•IFT122•IFT43, and IFT139 were mixed on ice such that the final molar ratio for each protein was ∼1. Following 15 min incubation, the sample was loaded onto a Superose 6 Increase 3.2/300 SEC column pre-equilibrated with SEC buffer on an ÄKTA go^TM^ system (Cytiva). Fractions were analyzed by SDS-PAGE on 4–12% Bis-Tris gels (Thermo Fisher Scientific) with ReadyBlue™ staining (Sigma-Aldrich).

### Single-molecule motility assays

Microtubules were polymerized from porcine tubulin (Cytoskeleton). A mixture comprising 10 mg/ml tubulin, 1 mM GTP, 1 mM MgCl_2_, 1 mM DTT and 10% DMSO was assembled in BRB80 (80 mM PIPES pH 6.9, 2 mM MgCl_2_, 1 mM EGTA) on ice, then incubated at 37 °C for 30 min. Following the addition of an equal volume of BRB80 + 40 µM taxol, the solution was incubated for 10 min at 37 °C, then stored at ambient temperature. For fluorescent visualization and surface attachment, 10% of HiLyte 488 tubulin and 10% biotin-tubulin (Cytoskeleton) was included in the polymerization mixture, respectively.

Motility assays were carried out in flow chambers assembled between glass slides, biotin-PEG coverslips and double-sided tape. Flow chambers were sequentially incubated with (i) blocking solution (0.75% Pluronic F-127, 5 mg/mL casein) for 15 min, followed by two washes with buffer M (50 mM Tris-HCl pH 7.5, 50 mM KCl, 2 mM MgCl_2_, 1 mM EGTA, 1 mM DTT, 20 µM taxol); (ii) 0.5 mg/mL neutravidin for 2 min, followed by two washes with buffer M; (iii) appropriately diluted HiLyte 488, biotinylated microtubules for 2 min, followed by two washes with buffer M supplemented with 1 mg/mL casein (buffer M-casein); (iv) 2 nM of TMR-labeled dynein-2 holoenzyme in assay solution (buffer M-casein, supplemented with 1 mM Mg-ATP, 20 mM glucose, 71 mM β-mercaptoethanol, 300 µg/mL glucose oxidase and 60 µg/mL catalase). For motility assays with IFT-A, WT Dyn2 was incubated with a 5-fold molar excess of IFT-A (10 nM) for 30–45 min on ice prior to loading into the flow chamber. Where indicated, the assay solution was supplemented with 10 nM inducible homodimerizer (AP20187; APExBIO) to stabilize FKBP^F36V^-containing constructs (Dyn2•IFT54^Seg^, Dyn2•IFT54^Seg-mut^, and Dyn2•40xLeash) and incubated for 15 min on ice prior to loading into the flow chamber. For motility assays assessing the contribution of the IC-LC subcomplex, 4 nM TMR-labeled DHC2-LIC3•IFT54^Seg/Seg-mut^ was incubated with 10 nM inducible dimerizer prior to loading into the flow chamber. Assays were performed either in the absence of the IC-LC subcomplex or following incubation with IC-LC subcomplex at a 5-fold molar excess (20 nM) for 30–45 min on ice before loading into the flow chamber. Single-molecule assays for brightness calibration used monomeric and GST-dimerized dynein-2 motor domains (0.5–2 nM), 150 mM KCl and 10 µM Mg-ATP to obtain isolated single molecules.

### TIRF microscopy

Fluorescently labeled molecules were visualized on an Eclipse Ti-E inverted microscope with a CFI Apo TIRF 1.49-N.A. oil objective, Perfect Focus System, H-TIRF module, LU-N4 laser unit (Nikon) and a quad band filter set (Chroma). Images were recorded with 100 ms exposures on an iXon DU888 Ultra EMCCD camera (Andor), controlled with NIS-Elements AR Software (Nikon). The microscope was kept in a temperature-controlled environmental chamber (Okolab) operating at 25 °C for *in vitro* assays and 37 °C for live-cell imaging. Files were imported into Fiji (ImageJ, NIH)^44^ for analysis.

#### *In vitro* single-molecule imaging

A single frame of HiLyte488 labeled microtubules was first acquired using the 488 nm channel. Immediately after, TMR-labeled dynein-2 was imaged for 30 s using the 561 nm channel. Kymographs were generated in Fiji by tracing individual microtubules in the 488 nm channel, storing their coordinates in the ROI Manager, and applying these traces to the corresponding 561 nm channel movie. Microtubule lengths were determined from the same traces by converting pixel distances to µm (0.089 µm/pixel). Binding events, displacement, duration, and track intensity were measured from kymographs. Background intensity was measured from an event-free region of each kymograph and subtracted from track intensities. To select single dynein-2 complexes (containing two labeled DHC2 copies) and exclude possible aggregates, only tracks with background-subtracted intensities below 473 A.U., corresponding to the 95^th^ percentile of the GST-Dyn2_motor_ dimer intensity distribution, were included. Landing rates were calculated from the total number of binding events per microtubule. Processive events were defined as tracks with a displacement >0.5 µm and duration >1 s. The numbers of total binding and processive events were normalized to microtubule length (µm), acquisition time (min), and motor concentration (nM). Velocity and run length were determined from processive events. Tracks terminating within two pixels of any kymograph boundary were censored from run length analysis because their endpoints were not observed (as indicated by ticks in the corresponding survival plots). Average run lengths were determined by fitting a one-phase exponential decay to the Kaplan-Meier survival curves. Diffusive events, defined as tracks displaying back-and-forth movement without clear directionality, were counted from individual kymographs and normalized to microtubule length (µm), acquisition time (min), and motor concentration (nM). Graphing, curve fitting and statistical analysis were performed in Prism10 (GraphPad).

#### Live-cell imaging

150,000 cells were seeded onto a 35 mm high glass bottom dish (Ibidi) and grown for 16–24 h. Cells were then starved for 24 h in serum-free media [DMEM/F12, HEPES, with no phenol red] (Gibco) to induce ciliogenesis. Live-cell TIRF imaging was performed at 37 °C with 100 ms exposures. Cells were imaged in 30 s movies, for no longer than 1 h per dish. For analysis, time-lapse movies were imported into Fiji, and time-averaged projections were generated to trace individual cilia using the segmented line tool. Cytoplasmic background fluorescence was measured by drawing a polygonal region within the cell. Ciliary length and fluorescence intensity along each cilium were extracted, and background subtracted from fluorescence measurements. These were then plotted either as the mean fluorescence intensity per cilium or as fluorescence intensity profiles along the ciliary length, averaged across multiple cilia. For the latter, the position along each line scan was normalized to ciliary length, such that the ciliary base and tip corresponded to x = 0 and x = 1, respectively. Fluorescence profiles were then linearly interpolated onto 51 equally spaced positions along the normalized ciliary length and averaged across cilia, with SEM calculated at each normalized position. Kymographs of mNG-DHC2 (Dyn2^WT^ or Dyn2^Mut^) movement along cilia were generated in Fiji by applying the ciliary coordinates traced from time-averaged projections to the corresponding time-lapse movies.

### Negative-stain EM

Following SEC, dynein-2 holoenzyme samples (WT, RAE and Dyn2•IFT54^Seg^) were diluted to 20–40 nM in SEC buffer and prepared for negative stain electron microscopy using the following method: 2.5 µL of the sample was added to a glow-discharged continuous carbon grid (TAAB), incubated for 10 s, lightly blotted, stained in three sequential drops of 2% uranyl acetate, thoroughly blotted and left to air-dry. Micrographs were collected on a JEM-1400Flash microscope (JEOL) at 120 kV equipped with a 4k x 4k CMOS Rio camera (Gatan) at a nominal magnification of 40,000X, corresponding to a 1.4 Å/pixel sampling. Image processing was initially performed in cryoSPARC^45^. WT and RAE dynein-2 particles were picked, extracted into 500-pixel boxes, and low-pass filtered to 15 Å using EMAN2^46^. Motor-motor separation was measured by drawing a line between the centers of the motor domains in Fiji. To generate composite class averages, particles were picked automatically, initially using a blob picker, followed by a template picker once initial 2D class averages were generated. Templates of i) the tail domain, ii) a single motor domain and iii) two stacked motor domains were used separately to pick particles centered on each of these features. Particle coordinates for each group were then imported into RELION v5.0.4^47^, where 2D class averages were generated and repositioned onto the original micrographs as described^48^. Repositioning was performed sequentially with class averages from the tail group repositioned onto micrographs containing the motor or phi class averages or vice versa.

### Cryo-EM three-dimensional variability analysis

To assess conformational variability within the dynein-2 tail, a cryo-EM dataset of 61,753 dynein-2 holoenzyme tail particles^8^ was subjected to 3D variability analysis in cryoSPARC using standard settings in simple mode with 7.5 Å and 8 Å filter resolutions set for variability and display jobs respectively.

### AlphaFold structural predictions

Structural predictions were performed using AlphaFold3 (AF3)^25^ without the use of templates. The interaction screen was performed using the amino acid sequences corresponding to the DHC2 tail (residues 1-1090) and LIC3 as bait and each subunit of IFT-A and IFT-B as prey. Human protein sequences and their orthologs in *C. elegans* and *C. reinhardtii* were retrieved from UniProt or UniParc. For each prediction, the minimum predicted aligned error (PAE) between DHC2 and the prey protein was extracted from the AF3 output JSON file and subsequently averaged across the five generated models. Conservation scores were calculated using ConSurf^49^. Visualization and structural alignment were carried out in UCSF ChimeraX^50^.

### GST-pulldown assay

20 µL aliquots of Glutathione Sepharose™ 4B beads (Cytiva) were washed with 2 x 1 mL buffer B in separate 1.5 mL microfuge tubes and pelleted by centrifugation at 96 g for 2 min. Beads were incubated with 0.4 nmol of the indicated GST construct (GST, GST-IFT54^Seg^, or GST-IFT54^Seg-mut^) for 1 h at 4 °C with rotation. The beads were pelleted as above, the supernatants discarded, and the beads washed with 1 mL buffer B followed by 1 mL buffer B supplemented with 0.2 mM ATP. Each GST-loaded bead sample was then incubated with 0.1 nmol of either WT Dyn2 or Dyn2^Mut^ for 2 h at 4 °C with rotation. Beads were pelleted as above and washed twice with 1 mL buffer B supplemented with 0.2 mM ATP. Bound proteins were eluted in 50 µL buffer B supplemented with 0.2 mM ATP and 30 mM reduced glutathione (GSH; Sigma-Aldrich). Interacting proteins were analyzed by SDS-PAGE using 4–12% Bis-Tris gels and visualized by ReadyBlue staining. As input controls, 1.5 µg of each GST construct and 1.0 µg of each dynein-2 complex were loaded onto SDS-PAGE gels.

### IFT train models

For the anterograde IFT train, composite cryo-ET map EMDB-15261 containing IFT-A, IFT-B and dynein-2^30^ was used for docking individual cryo-ET maps of IFT-B1 (EMDB-15978), IFT-B2 (EMDB-15979), and IFT-A (EMDB-15980)^29^ using ChimeraX (Fit in Map tool). The single-particle cryo-EM structures of IFT-A (PDB-8BBG)^23^ and dynein-2 (PDB-6SC2)^8^ were docked into the respective maps. AF3 models were generated for IFT-B1 (IFT38, IFT46, IFT52, IFT56, IFT57, IFT70, IFT88) and IFT-B2 (IFT20, 38, 54, 57, 80, 172) and flexibly fitted into the maps using ISOLDE^51^ with adaptive distance restraints^52^ using PDB-8BD7^29^ as a guide. An AF3 model of IFT-B1 (IFT38, 52, 57, 88) and Kif3 (Kif3A, Kif3B, Kap3) was aligned to IFT-B1 using ChimeraX (Matchmaker tool, reference chain IFT88) to indicate the kinesin-2 location. For the retrograde IFT train, anterograde atomic models were flexibly fitted into EMDB-19515 using ISOLDE with adaptive distance restraints and PDB-8RUY^17^ as a guide.

### Mammalian cell constructs

For CRISPR-Cas9-mediated knockout (KO) of IFT54, the following guide RNA (gRNA) targeting IFT54 in IMCD-3 cells was designed using Benchling software and cloned into the pX330 vector (gift from Feng Zhang; Addgene plasmid #42230):

gRNA: 5’-TGAACGCCGCAGTGGTGCGG-3’ targeting exon 1 of IFT54

For stable expression of mNeonGreen (mNG) tagged dynein-2 heavy chain (DHC2) in IMCD-3-FlpIn cells, the human DHC2 open reading frame (ORF) in the pEF5-FRT vector with N-terminal mNG, FLAG and Pre-Scission Protease (PP) tags was used as described^18^. The ORF carrying mutations designed to disrupt IFT54^Seg^ binding (Dyn2^Mut^; Y624A, I627A, D628K, L640A, A643I, E647A) was similarly inserted into the pEF5-FRT vector. For stable expression of mScarlet (mSc) tagged IFT122 and DHC2, using the Super PiggyBac system (System Biosciences), the relevant ORFs were inserted into the PB-EF1a-MCS-IRES-Neo vector with C-terminal or N-terminal TEV, FLAG, PP, mSc tags, respectively. Stable expression of mNG-tagged IFT54 was similarly achieved using the Super PiggyBac system. The ORF encoding either wild-type IFT54 (IFT54^WT^) or carrying the IFT54 mutations designed to disrupt DHC2 binding (IFT54^Seg-mut^; L540A, V541E, K543D, I544A, T547A, K548E), was inserted into a different PB-EF1a-MCS-IRES-BSD vector with N-terminal mNG, FLAG and PP tags. Constructs encoding the IFT54 leash mutants were generated by inserting disordered linkers of 5, 10 or 40 amino acids between IFT54^Seg^ (residues 476–570) and the coiled-coil domain (residues 571–691) of IFT54. The linker sequences consisted of either full-length or truncated versions of a 40-residue flexible linker (2xASGAGGSEGGGSEGGTSGAT)^43^. Stable expression of these constructs was achieved using the same procedure as for mNG-tagged IFT54^WT^ and IFT54^Seg-mut^. The construct encoding the IFT139•IFT54^Seg^ chimera was generated by fusing the IFT54^Seg^ sequence to the N-terminus of IFT139, with the two sequences separated by the same 40-residue flexible linker. IFT139^WT^ and IFT139•IFT54^Seg^ constructs were inserted into the PB-EF1a-MCS-IRES-Neo vector with N-terminal mSc, TEV, FLAG and PP tags, as described above.

### Genome editing and verification

CRISPR-Cas9 KO of IFT54 in IMCD-3 cells was performed as previously described, with minor modifications^53^. The pX330 construct described above was used for transfection. IMCD-3-FlpIn cells were seeded in 6-well plates and transfected at 50–60% confluency. For each transfection, 1.2 µg of the respective pX330 construct was combined with 1.2 µg of the GFP reporter plasmid pAcGFP1-C1 (Clontech), giving a total of 2.4 µg plasmid DNA. DNA was transfected using 8.5 µL Lipofectamine™ 2000 (Thermo Fisher Scientific) in 300 µL Opti-MEM reduced-serum medium (Thermo Fisher Scientific). As a positive transfection control, cells were transfected with 2.4 µg pAcGFP1-C1 alone. After a 48 h incubation period at 37 °C, successfully transfected GFP-positive (GFP+) cells were selected by fluorescence-activated cell sorting (FACS). The resulting GFP+ population was cultured for 2 weeks before a second round of FACS to sort individual cells. Single cells were sorted into 96-well plates containing 150 µL of conditioned medium per well (prepared by sterile filtration of a 1:1 mixture of fresh medium and medium collected from cells in exponential growth phase). Clonal populations derived from single cells were progressively expanded from 96-well plates into 24-well plates, 12-well plates, and finally T25 flasks. To identify IFT54 KO clones, genomic DNA was isolated using QuickExtract DNA Extraction Solution (Lucigen) and the targeted regions were amplified by PCR. PCR products were cloned into the pJET1.2/blunt vector (Thermo Fisher Scientific) and subjected to multiple rounds of Sanger sequencing (Eurofins Genomics) to identify clones carrying consistent insertions or deletions in IFT54 that resulted in frameshifts and premature stop codons. Loss of IFT54 expression was further validated by Western blot.

### Mammalian cell protein expression

Stable expression of mNG-DHC2 (both Dyn2^WT^ and Dyn2^Mut^) was performed in previously generated DHC2 KO cell lines^18^. Briefly, cells were co-transfected with 0.5 µg of the expression plasmid for mNG-DHC2, carrying a hygromycin resistance marker, and 4.5 µg pOG44 (Flp Recombinase expression vector; gift from Peter K. Jackson) using Lipofectamine^TM^ 2000. Hygromycin (200 µg/mL) was added to the medium 2 days post-transfection, and after 2–3 weeks of selection, single colonies were harvested and screened by PCR for successful incorporation of the gene of interest.

Stable expression of other proteins (mSc-tagged IFT122, DHC2 and IFT139; mNG-tagged IFT54) was achieved using the Super PiggyBac transposon vector system (System Biosciences). Cells in 6-well plates were co-transfected with 0.5 µg of the PiggyBac plasmid containing the gene of interest and either a geneticin or blasticidin resistance marker, together with 0.2 µg of the Super PiggyBac transposase expression vector, using Lipofectamine^TM^ 2000. Selection was initiated 2 days after transfection using geneticin (500 µg/mL) for mSc-tagged proteins or blasticidin (50 µg/mL) for mNG-tagged IFT54. Cells were maintained under selection until confluent and screened by live-cell TIRF microscopy to confirm expression of the fluorescently tagged proteins.

mNG-tagged Dyn2^WT^ and Dyn2^Mut^ were co-expressed with mSc-tagged IFT122. mNG-tagged IFT54^WT^ and IFT54^Seg-mut^ were co-expressed with mSc-DHC2 or mSc-IFT139 (WT or IFT139•IFT54^Seg^ chimera). For continued culture, growth medium containing either 100 µg/mL hygromycin, 500 µg/mL geneticin, or 50 µg/mL blasticidin was used. For cell lines co-expressing two labeled proteins, the corresponding antibiotics were used in combination.

### Immunoblotting

Cells were lysed in RIPA buffer (Thermo Fisher Scientific) containing 50 mM Tris pH 8.0, 150 mM NaCl, 1.0% Triton X-100, 0.5% sodium deoxycholate, and 0.1% SDS, supplemented with cOmplete EDTA-free Protease Inhibitor Cocktail (Roche). Samples were incubated on ice for 30 min and, where necessary, sonicated (1 s on, 1 s off) for a total of 20 s. Lysates were clarified by centrifugation at 16,300 g for 15 min at 4 °C. Total protein concentration was determined by Bradford assay (Bio-Rad), and samples were normalized to 25 µg total protein before separation by SDS-PAGE on 4– 12% Bis-Tris gels (Thermo Fisher Scientific). Proteins were wet-transferred onto nitrocellulose membranes (0.45 µm pore size) using freshly prepared transfer buffer (25 mM Tris base, 192 mM glycine, and 10% methanol) at 350 mA and 100 V for 1–1.5 h. Following transfer, membranes were briefly rinsed with TBS (20 mM Tris base and 150 mM NaCl) and stained with 0.1% Ponceau S (Sigma-Aldrich) to assess protein transfer. Membranes were washed 2 x 5 min with Milli-Q water, followed by a 5 min wash with TBS-T (20 mM Tris base, 150 mM NaCl, and 0.02% Tween 20). Membranes were then blocked for 1 h at room temperature in TBS-T containing 5% (w/v) skimmed milk powder (Milk:TBS-T), followed by 2 x 5 min washes with TBS-T. Membranes were then incubated overnight at 4 °C with agitation with the appropriate primary antibodies diluted in 3% (w/v) Milk:TBS-T: monoclonal ANTI-FLAG® M2 mouse antibody (1:1,000; Sigma-Aldrich) for detection of mNG-FLAG-DHC2; polyclonal anti-TRAF3IP1 rabbit antibody (1:500; Proteintech) for detection of mNG-IFT54; and anti-GAPDH rabbit antibody (1:5,000; Cell Signaling Technology) for detection of GAPDH as a loading control. Membranes were subsequently washed 4 x 15 min with TBS-T and incubated for 1 h at room temperature with Goat Anti-Mouse IgG StarBright Blue 700 (1:1,000; Bio-Rad) and Goat Anti-Rabbit IgG (H+L) Alexa Fluor 647 (1:1,000; Invitrogen) secondary antibodies diluted in 3% (w/v) Milk:TBS-T. Finally, membranes were washed 4 x 15 min with TBS-T and imaged using an Invitrogen iBright FL1000 Imaging System for fluorescence detection of StarBright Blue 700 and Alexa Fluor 647.

### Molecular dynamics simulations

Starting atomic models for molecular dynamics (MD) simulations comprised DHC2 tail (residues M438–S937) and LIC3, with or without IFT54^Seg^ (residues S476–S570) or IFT54^Seg^ α-helix (residues K536–P558). The bent starting state was obtained from an AF3 model of DHC2 tail, LIC3, and IFT54^Seg^. The straight starting state was obtained from an AF3 model of two copies of DHC2 tail, LIC3, and IFT54^Seg^ and single copies of WDR34 and WDR60 (Fig. 5E). We constructed five systems to examine the intrinsic conformational dynamics of DHC2, the effect of IFT54^Seg^ binding, and whether the IFT54^Seg^ α-helix alone is sufficient to produce this effect (Table S1): bent DHC2-LIC3 bound to IFT54^Seg^ including its disordered loops (MD#1); bent DHC2-LIC3 bound to the IFT54^Seg^ α-helix alone (MD#2); bent DHC2-LIC3 without IFT54^Seg^ (MD#3); straight DHC2-LIC3 without IFT54^Seg^ (MD#4); and straight DHC2-LIC3 bound to the IFT54^Seg^ α-helix alone (MD#5). Each system was solvated in a rectangular TIP3P water box with 20 Å of padding in the x and y dimensions and 5 Å on each side in z, corresponding to initial minimum separations of approximately 40 Å in x and y and 10 Å in z between periodic images of the protein. K^+^ and Cl^-^ ions were added to neutralize the system and obtain a final KCl concentration of 150 mM. Simulations were performed with NAMD3^54^ using the CHARMM36m^55^ all-atom additive protein force field. A 2-fs integration time step was used. The temperature was maintained at 310 K using a Langevin thermostat with a damping coefficient of 1 ps^−1^, and the pressure was maintained at 1 atm using a Langevin piston Nosé–Hoover barostat with an oscillation period of 100 fs and a damping constant of 50 fs. Long-range electrostatic interactions were computed by the particle-mesh Ewald method and van der Waals interactions were evaluated with a 12 Å cutoff. With all protein atoms fixed, solvent and ions were minimized for 10,000 steps and equilibrated for 2 ns. After release of the fixed-atom constraints, the full system was minimized for another 10,000 steps. C_*α*_ atoms were then individually restrained by harmonic positional potentials (1 kcal mol^−1^ Å^−2^) during 5 ns of equilibration, followed by 10 ns of equilibration after release of these positional restraints. Three 410 ns production replicas were performed per system, yielding 1.23 µs per condition and 6.15 µs of aggregate production sampling (Table S1). To limit overall rotation of the elongated DHC2-LIC3 complex within the simulation cell while preserving hinge dynamics, a weak rotational restraint implemented using NAMD Colvars (Orientation)^56,57^ was applied to the collective orientation defined by Cα atoms of three DHC2 tail segments (I775–F813, A833–H857 and L878–R934) with a scaled force constant of 10 kcal mol^−1^ Å^−2^ and remained active throughout the simulations. The helical conformational state of DHC2 was quantified using the three-point bending angle defined by the centers of mass of C_*α*_ atoms of residues A598–N605, F610–A614 (hinge) and K618–S626. The corresponding angles were 134° in the bent starting structure and 158° in the straight starting structure. Angle time courses were inspected separately for each replica, and the three trajectories for each condition were combined to obtain the collective angle distribution.

### Statistical analysis

Statistical analyses were performed with GraphPad Prism v10.2.2. Pairwise comparisons were made using Mann-Whitney tests. Multiple comparisons were made using one-way ANOVA followed by Kruskal-Wallis tests, which do not assume normal distributions.

**Table S1.** MD simulation systems and sampling.

| **MD ID** | **Initial DHC2 state** | **IFT54<sup>Seg</sup> construct** | **# of MD runs x length** | **Aggregate sampling** | **System Size (at-oms)** |
|---|---|---|---|---|---|
| MD#1 | Bent | Full IFT54<sup>Seg</sup> (resi-dues 476–570; in-cludes disordered loops) | 3 x 410 ns | 1.23 µs | 313,813 |
| MD#2 | Bent | IFT54<sup>Seg</sup> α-helix alone (residues 536–558) | 3 x 410 ns | 1.23 µs | 258,715 |
| MD#3 | Bent | None | 3 x 410 ns | 1.23 µs | 258,786 |
| MD#4 | Straight | None | 3 x 410 ns | 1.23 µs | 266,303 |
| MD#5 | Straight | IFT54<sup>Seg</sup> α-helix alone (residues 536–558) | 3 x 410 ns | 1.23 µs | 266,190 |

## Acknowledgments

We thank members of the Roberts and Toropova labs for discussions; Andrew Carter (MRC-LMB) for feedback on the manuscript; Stephanie Barker for laboratory management; Charlotte Melia and Raman Dhaliwal for electron microscopy support; and the COMSIC facility (University of Oxford) for image processing support.

## Author contributions

Conceptualization: AJR, KT, FGS

Investigation: FGS, MGo, AGM, FEAJ, MGu, KT, AJR Funding acquisition: AJR, KT, MGu

Supervision: AJR, KT, MGu Writing – original draft: AJR, FGS

Writing – review & editing: FGS, MGo, AGM, FEAJ, MGu, KT, AJR

---

**Fig S1.**
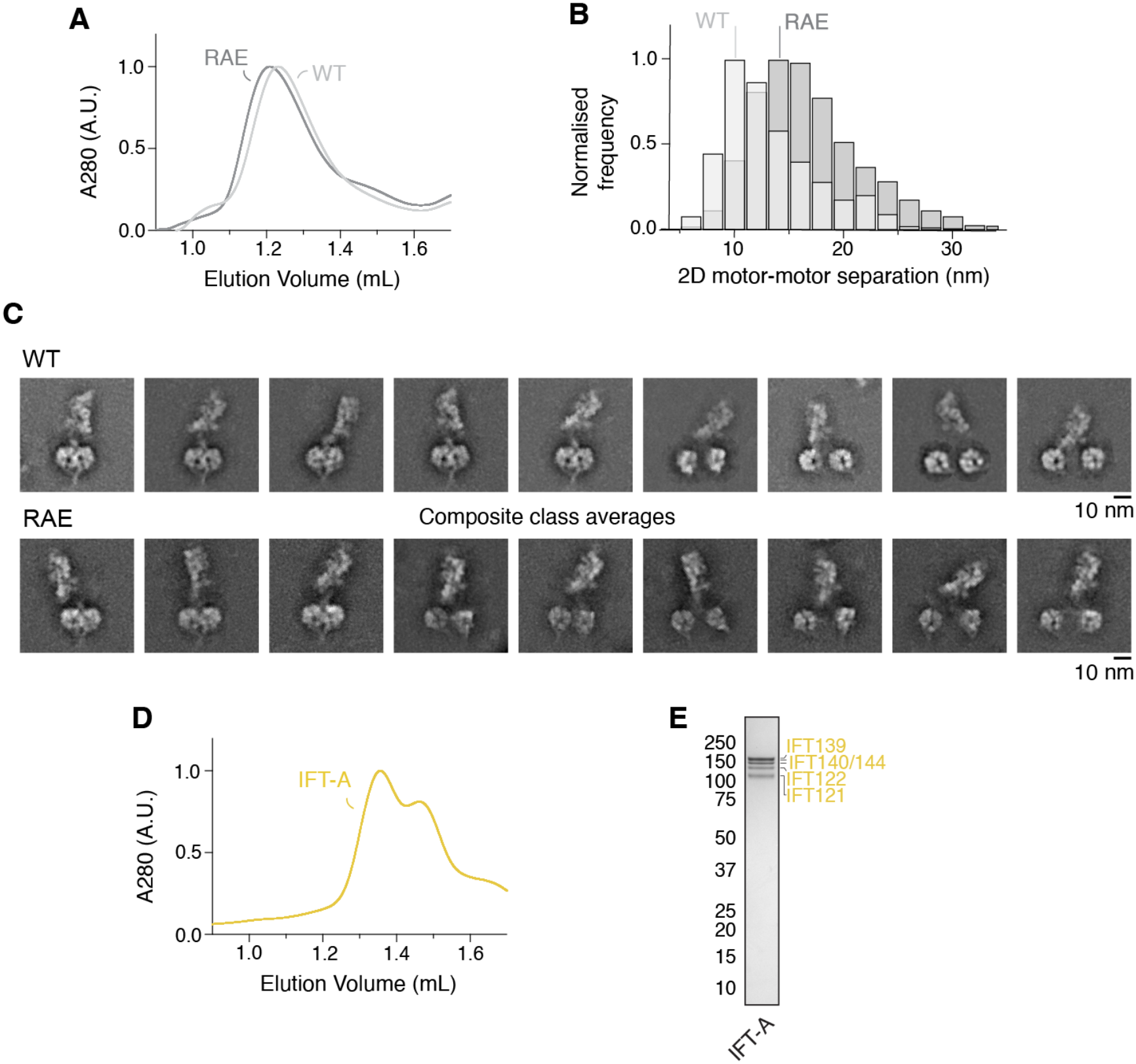
Purification and analysis of dynein-2 and IFT-A. **A)** Size-exclusion chromatograms of WT (light gray) and RAE (dark gray) dynein-2 complexes after affinity purification and TMR-labeling reaction. **B)** Histogram of 2D motor–motor distances for WT (light gray) and RAE (dark gray) Dyn2. WT n = 1245 and RAE n = 1341 individual particles from negative stain EM analyzed. **C)** Composite EM class averages of WT and RAE Dyn2. **D)** Size exclusion chromatogram of reconstituted IFT-A complex after *in vitro* assembly of IFT144•IFT140, IFT122•IFT121•IFT43 and SNAP-IFT139. **E)** SDS-PAGE of reconstituted IFT-A complex.

**Fig S2.**
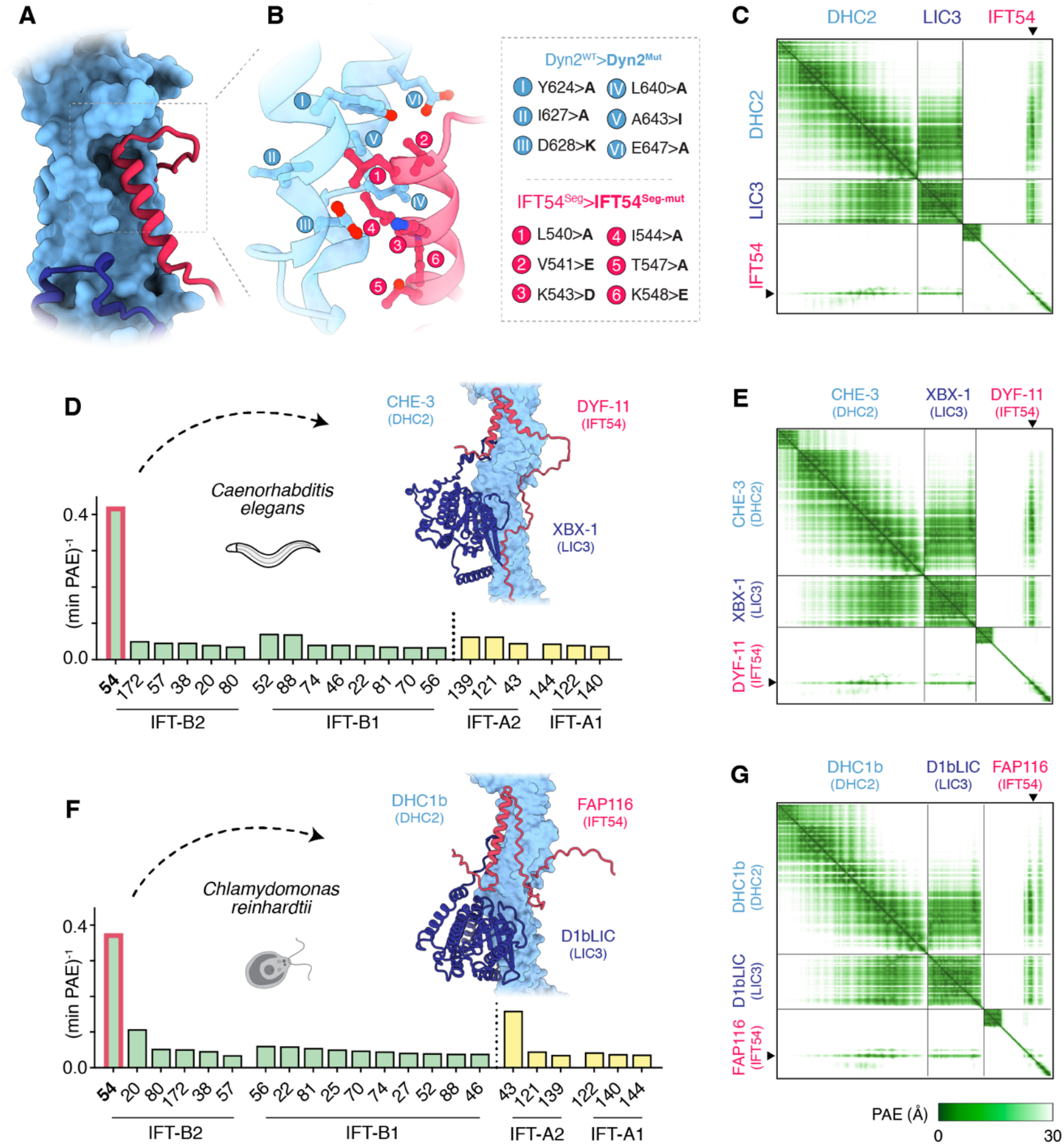
Confidence of predicted DHC2•IFT54^*Seg*^ interfaces in different ciliated eukaryotes. **A)** AlphaFold3 model of the human DHC2 tail binding pocket (surface representation, light blue) accommodating the IFT54^Seg^ α-helix (cartoon representation, magenta). A portion of LIC3 (cartoon representation, dark blue) is also visible at the bottom. **B)** Close-up of the subset of interface residues selected for mutagenesis to disrupt the DHC2 tail-IFT54^Seg^ interaction. Blue numerals denote DHC2 tail residues, magenta numerals denote IFT54^Seg^ α-helix residues. The mutations introduced to generate the Dyn2^Mut^ and IFT54^Seg-mut^ are listed to the right. **C)** Predicted aligned error (PAE) plot for the AlphaFold3-predicted complex of human DHC2 tail, LIC3 and IFT54. Low PAE values at the DHC2 tail-IFT54^Seg^ interface indicate high confidence in the predicted interaction (black arrowhead). **D)**AlphaFold3 screen of the *Caenorhabditis elegans* CHE-3 (DHC2) tail and XBX-1 (LIC3) against individual IFT-B (green; 14 subunits, as IFT25 and IFT27 are not reported in this organism) and IFT-A (yellow; 6 subunits) proteins. The plot shows the inverse average minimum PAE between the DHC2 tail and each IFT subunit, with higher values indicating greater confidence in the predicted interaction. DYF-11 (IFT54; magenta) exhibits the strongest predicted interaction with the dynein-2 tail, consistent with the corresponding screen using the human proteins. **E)** Predicted aligned error (PAE) plot for the AlphaFold3 prediction of the *C. elegans* CHE-3 tail, XBX-1, and DYF-11 complex. The low PAE values at the DHC2^tail^-IFT54^Seg^ interface indicate high confidence in the predicted interaction (black arrowhead), consistent with the corresponding human prediction. **F)** Same as (D), but for *Chlamydomonas reinhardtii* orthologs. **G)** Predicted aligned error (PAE) plot for the AlphaFold3 prediction of the *C. reinhardtii* DHC1B^tail^ (DHC2^tail^), D1BLIC (LIC3), and FAP116 (IFT54) complex. The low PAE values at the DHC2^tail^-IFT54^Seg^ interface indicate high confidence in the predicted interaction (black arrowhead), consistent with the corresponding predictions for the human and *C. elegans* complexes.

**Fig S3.**
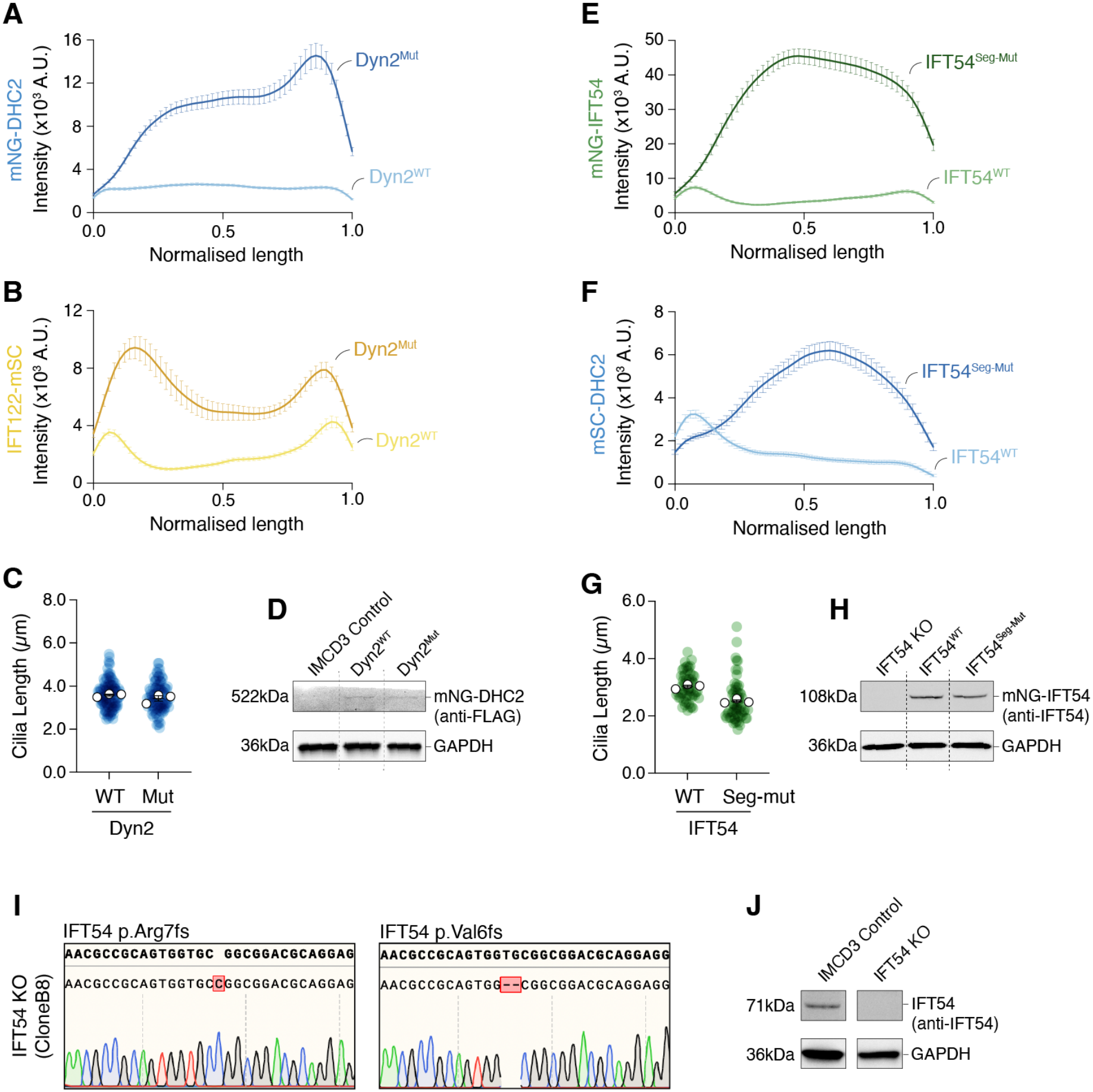
Characterization of DHC2•IFT54^*Seg*^ interface mutants. **A)** Plots of the average mNG-DHC2 fluorescence intensity along cilia of DHC2 KO cells stably expressing either Dyn2^WT^ (light blue) or Dyn2^Mut^ (dark blue). Line scans were normalized to ciliary length such that the ciliary base (x = 0) and tip (x = 1) correspond to the start and end, respectively, of each individual line scan. Traces show mean intensity (±SEM); Dyn2^WT^ n = 128; Dyn2^Mut^ n = 104 cilia analyzed from three separate experiments. **B)** Plots of the average IFT122-mSc fluorescence intensity along cilia of DHC2 KO cells stably expressing either Dyn2^WT^ (light yellow) or Dyn2^Mut^ (dark yellow). Line scans were normalized to ciliary length such that the ciliary base (x = 0) and tip (x = 1) correspond to the start and end, respectively, of each individual line scan. Traces show mean intensity (±SEM); Dyn2^WT^ n = 125; Dyn2^Mut^ n = 104 cilia analyzed from three separate experiments. **C)** Quantification of cilia length in DHC2 KO cells stably expressing either Dyn2^WT^ or Dyn2^Mut^. Individual data points, blue circles; averages of separate experiments, white circles. Black lines, mean (±SEM). Dyn2^WT^ n = 128; Dyn2^Mut^ n = 104 cilia analyzed, three separate experiments. Unpaired two-tailed t test followed by Mann-Whitney test values, Dyn2^WT^ vs Dyn2^Mut^ p > 0.05. Disruption of the DHC2•IFT54^Seg^ interface, which specifically affects retrograde IFT, causes accumulation of IFT components in cilia while having a minor effect on ciliary length. This contrasts with dynein-2 and IFT-A null mutations, which cause accumulation of IFT components but also shorten cilia length ^58^. This is consistent with dynein-2 and IFT-A contributing to the structural integrity of anterograde IFT trains ^9^, and their loss thus causing both anterograde and retrograde defects. **D)** Western blot showing expression of FLAG-tagged mNG-DHC2 (WT vs Mut) in DHC2 KO cells. mNG-DHC2 detected using anti-FLAG, GAPDH used as loading control. IMCD-3 parental cell line used as negative control for anti-FLAG. **E)** Plots of the average mNG-IFT54 fluorescence intensity along cilia of IFT54 KO cells stably expressing either IFT54^WT^ (light green) or IFT54^Seg-mut^ (dark green). Line scans were normalized to ciliary length such that the ciliary base (x = 0) and tip (x = 1) correspond to the start and end, respectively, of each individual line scan. Traces show mean intensity (±SEM); IFT54^WT^ n = 56; IFT54^Seg-mut^ n = 62 cilia analyzed from three separate experiments. **F)** Plots of the average mSc-DHC2 fluorescence intensity along cilia of IFT54 KO cells stably expressing either IFT54^WT^ (light blue) or IFT54^Seg-mut^ (dark blue). Line scans were normalized to ciliary length such that the ciliary base (x = 0) and tip (x = 1) correspond to the start and end, respectively, of each individual line scan. Traces show mean intensity (±SEM); IFT54^WT^ n = 56; IFT54^Seg-mut^ n = 61 cilia analyzed from three separate experiments. **G)** Quantification of cilia length in IFT54 KO cells stably expressing either IFT54^WT^ or IFT54^Seg-mut^. Individual data points, green circles; averages of separate experiments, white circles. Black lines, mean (±SEM). IFT54^WT^ n = 56; IFT54^Seg-mut^ n = 61 cilia analyzed, three separate experiments. Unpaired two-tailed t test followed by Mann-Whitney test values, IFT54^WT^ vs IFT54^Seg-mut^ p < 0.0001. **H)** Western blot showing expression of mNG-IFT54 (WT vs Seg-mut) in IFT54 KO cells. mNG-IFT54 detected using anti-IFT54, GAPDH used as loading control. IFT54 KO cell line used as negative control for anti-IFT54. **I)** Genotype of the IFT54 KO cell line. Indels are highlighted by alignment to the reference sequence (on top). Clones were extensively Sanger sequenced to determine genotype (representative traces shown). The IFT54 KO clone (B8) was compound heterozygous, carrying two distinct frameshift-inducing indels. **J)** Western blot confirming loss of IFT54 protein expression in IFT54 KO clone. IFT54 detected using anti-IFT54, with GAPDH serving as loading control. The parental IMCD-3 cell line was included as a positive control for IFT54 expression.

**Fig S4.**
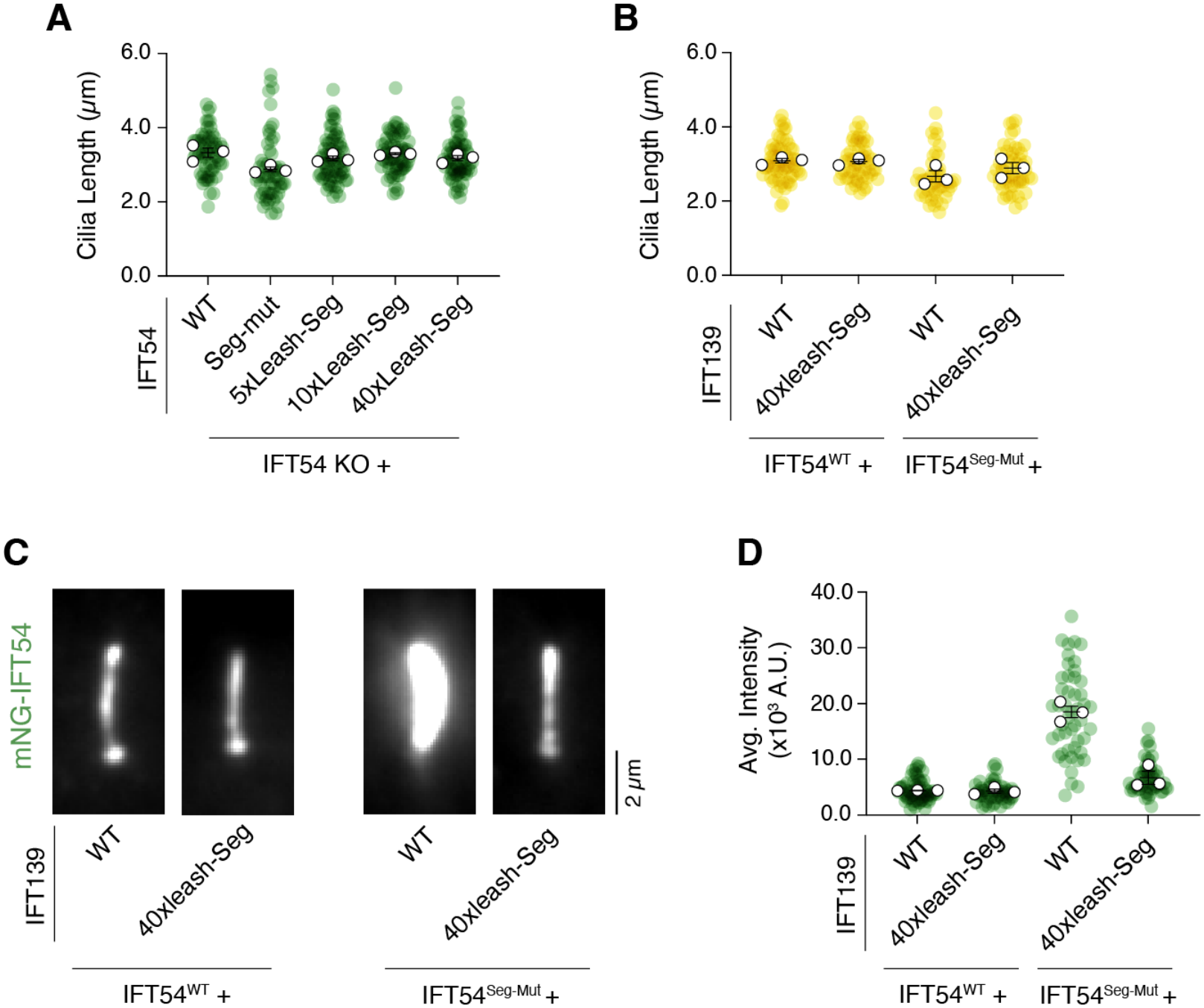
Analysis of IFT54 leash constructs and IFT139•IFT54^*Seg*^ chimera. **A)** Quantification of cilia length in the indicated cell lines. Individual data points, green circles; averages of separate experiments, white circles. Black lines, mean (±SEM). IFT54^WT^ n = 66; IFT54^Seg-mut^ n = 60; IFT54^5xLeash-Seg^ n = 78; IFT54^10xLeash-Seg^ n = 72; IFT54^40xLeash-Seg^ n = 73 cilia analyzed, three separate experiments. One-way ANOVA followed by Kruskal-Wallis test values, IFT54^WT^ vs IFT54^Seg-mut^ p < 0.0001, IFT54^WT^ vs IFT54^5xLeash-Seg^, IFT54^10xLeash-Seg^, IFT54^40xLeash-Seg^ p > 0.05. **B)** Quantification of cilia length in the indicated cell lines. Individual data points, yellow circles; averages of separate experiments, white circles. Black lines, mean (±SEM). IFT54^WT^ n = 68, 57; IFT54^Seg-mut^ n = 48, 55 cilia analyzed for mSc-IFT139^WT^ and mSc-IFT139^40xLeash-Seg^ respectively, three separate experiments. One-way ANOVA test values, IFT54^WT^+IFT139^WT^ vs IFT54^Seg-mut^+IFT139^WT^ p < 0.0001, IFT54^WT^+IFT139^WT^ vs IFT54^WT^+IFT139^40xLeash-Seg^, IFT54^Seg-mut^+IFT139^40xLeash-Seg^ p > 0.05. **C)** Time-averaged images of IFT54 KO cells stably expressing mNG-IFT54 (either WT or Seg-mut), together with mSc-IFT139 (WT or 40xLeash-Seg fusion). **D)** Plots of average mNG-IFT54 fluorescence intensity from line scans along the cilium length of the indicated cell lines. Individual data points, green circles; averages of separate experiments, white circles. Black lines, mean (±SEM). IFT54^WT^ n = 68, 57; IFT54^Seg-mut^ n = 48, 55 cilia analyzed for mSc-IFT139^WT^ and mSc-IFT139^40xLeash-Seg^ respectively, three separate experiments. One-way ANOVA test values, IFT54^WT^+IFT139^WT^ vs IFT54^Seg-mut^+IFT139^WT^ p < 0.0001, IFT54^WT^+IFT139^WT^ vs IFT54^WT^+IFT139^40xLeash-Seg^ p > 0.05, IFT54^WT^+IFT139^WT^ vs IFT54^Seg-mut^+IFT139^40xLeash-Seg^ p = 0.0001.

**Fig S5.**
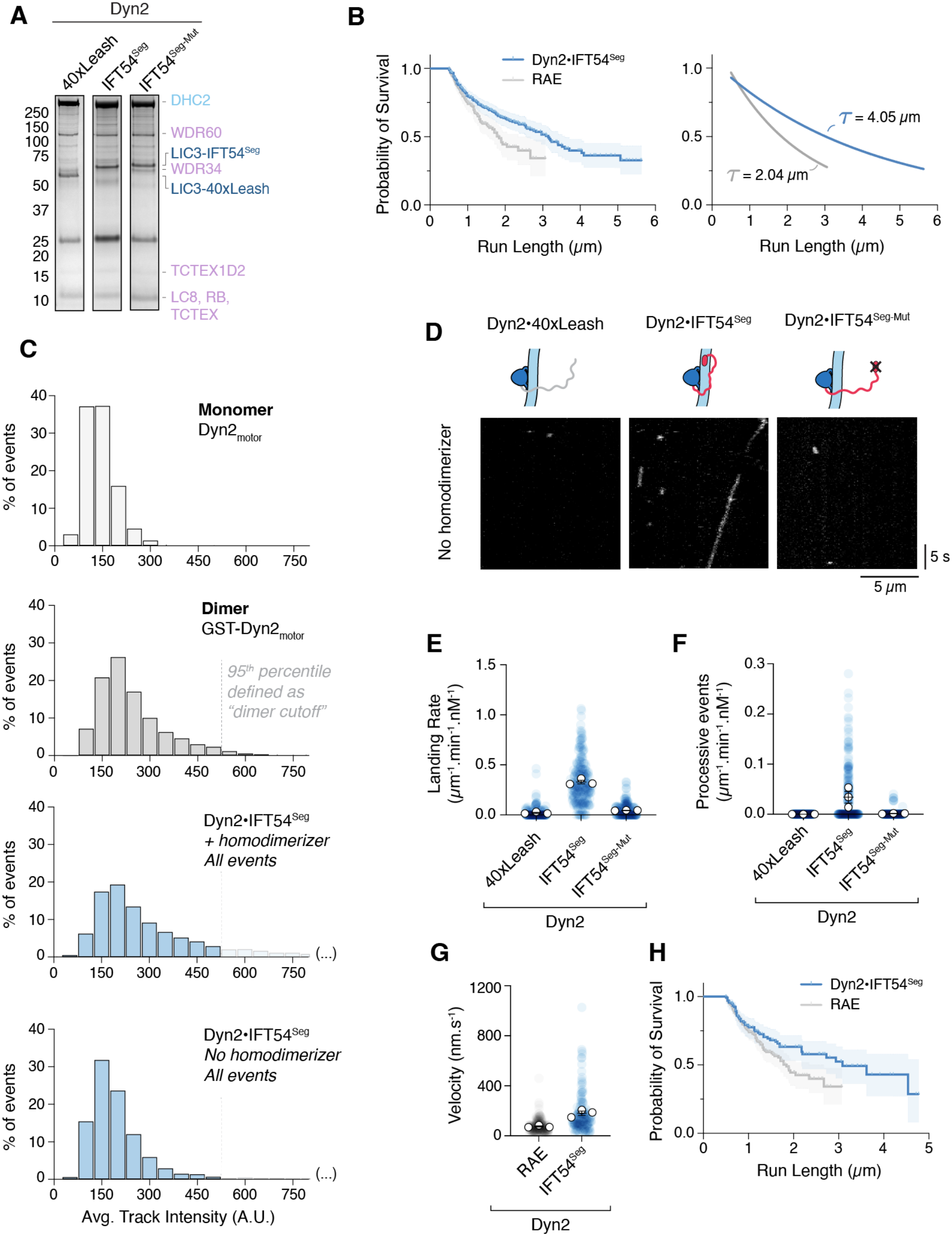
Purification, fluorescence intensity analysis, and motile properties of Dyn2•IFT54^*Seg*^ constructs. **A)** SDS-PAGE of purified Dyn2•40xLeash, Dyn2•IFT54^Seg^ and Dyn2•IFT54^Seg-mut^ dynein-2 complexes. **B)** Kaplan-Meier analysis of dynein-2 run lengths. Left, survival plots showing the distribution of run lengths for Dyn2•IFT54^Seg^ with inducible homodimerizer (blue) and RAE (gray) dynein-2 particles. Shaded regions indicate 95% confidence intervals. Right, single-exponential fits to the survival distributions yield run lengths (τ) of 4.05 µm (95% CI: 3.97-4.14) for Dyn2•IFT54^Seg^ and 2.04 µm (95% CI: 2.00-2.08) for RAE. Dyn2•IFT54^Seg^ n = 351 particles, RAE n = 287 particles. **C)** Frequency distribution of average track intensities for events detected by single-molecule TIRF on microtubules. Minimal Dyn2_motor_ and GST-Dyn2_motor_ constructs were used as monomeric and dimeric controls, respectively. The 95^th^ percentile of GST-Dyn2_motor_ track intensities (473 A.U.) was used to define the dimer cutoff, such that events above this threshold were excluded from analysis. Lower panels, distributions of Dyn2•IFT54^Seg^ track intensities with and without inducible homodimerizer. The cutoff is indicated by the dashed line and excluded events shown in gray. Dyn2_motor_ n = 3915 tracks, GST-Dyn2_motor_ n = 3298 tracks, Dyn2•IFT54^Seg^ (+ inducible homodimerizer) n = 2430 tracks, Dyn2•IFT54^Seg^ (no inducible homodimerizer) n = 1574 tracks. **D)** Top, illustration of each fusion construct. Bottom, corresponding representative kymographs of TMR-labeled Dyn2 along microtubules without inducible homodimerizer. **E)** Microtubule landing rate of Dyn2·40xLeash, Dyn2·IFT54^Seg^ and Dyn2·IFT54^Seg-mut^ without inducible homodimerizer. Measurements are shown per micrometer microtubule, per minute, per nM dynein-2. Average values per microtubule, blue circles; averages from each replicate, white circles. Black lines, mean (±SEM). Dyn2·40xLeash n = 197 microtubules, Dyn2·IFT54^Seg^ n = 249 microtubules, Dyn2·IFT54^Seg-mut^ n = 192 microtubules, three technical replicates. One-way ANOVA followed by Kruskal-Wallis test values, Dyn2·40xLeash vs Dyn2·IFT54^Seg^ p < 0.0001, Dyn2·40xLeash vs Dyn2·IFT54^Seg-mut^ p < 0.01. **F)** Number of processive events of Dyn2·40xLeash, Dyn2·IFT54^Seg^ and Dyn2·IFT54^Seg-mut^ without the inducible homodimerizer. Measurements are shown per micrometer microtubule, per minute, per nM dynein-2. Average values per microtubule, blue circles; averages from each replicate, white circles. Black lines, mean (±SEM). Dyn2·40xLeash n = 197 microtubules, Dyn2·IFT54^Seg^ n = 249 microtubules, Dyn2·IFT54^Seg-mut^ n = 192 microtubules, three technical replicates. One-way ANOVA followed by Kruskal-Wallis test values, Dyn2·40xLeash vs Dyn2·IFT54^Seg^ p < 0.0001, Dyn2·40xLeash vs Dyn2·IFT54^Seg-mut^ p > 0.05. **G)** Velocity of Dyn2·IFT54^Seg^ (without inducible homodimerizer) vs RAE dynein-2 particles. Individual data points, gray circles for RAE Dyn2 and blue circles for Dyn2·IFT54^Seg^; averages from each replicate, white circles. Black lines, mean (±SEM). Dyn2·IFT54^Seg^ n = 154 particles, RAE n = 303 particles, three technical replicates. Unpaired two-tailed t test followed by Mann-Whitney test values, Dyn2·IFT54^Seg^ vs RAE p < 0.0001. **H)** Left, survival plots showing the distribution of run lengths for Dyn2•IFT54^Seg^ (without inducible homodimerizer; blue) and RAE (gray) dynein-2 particles. Shaded regions indicate 95% confidence intervals. Dyn2·IFT54^Seg^ n = 138 particles, RAE n = 284 particles.

**Fig S6.**
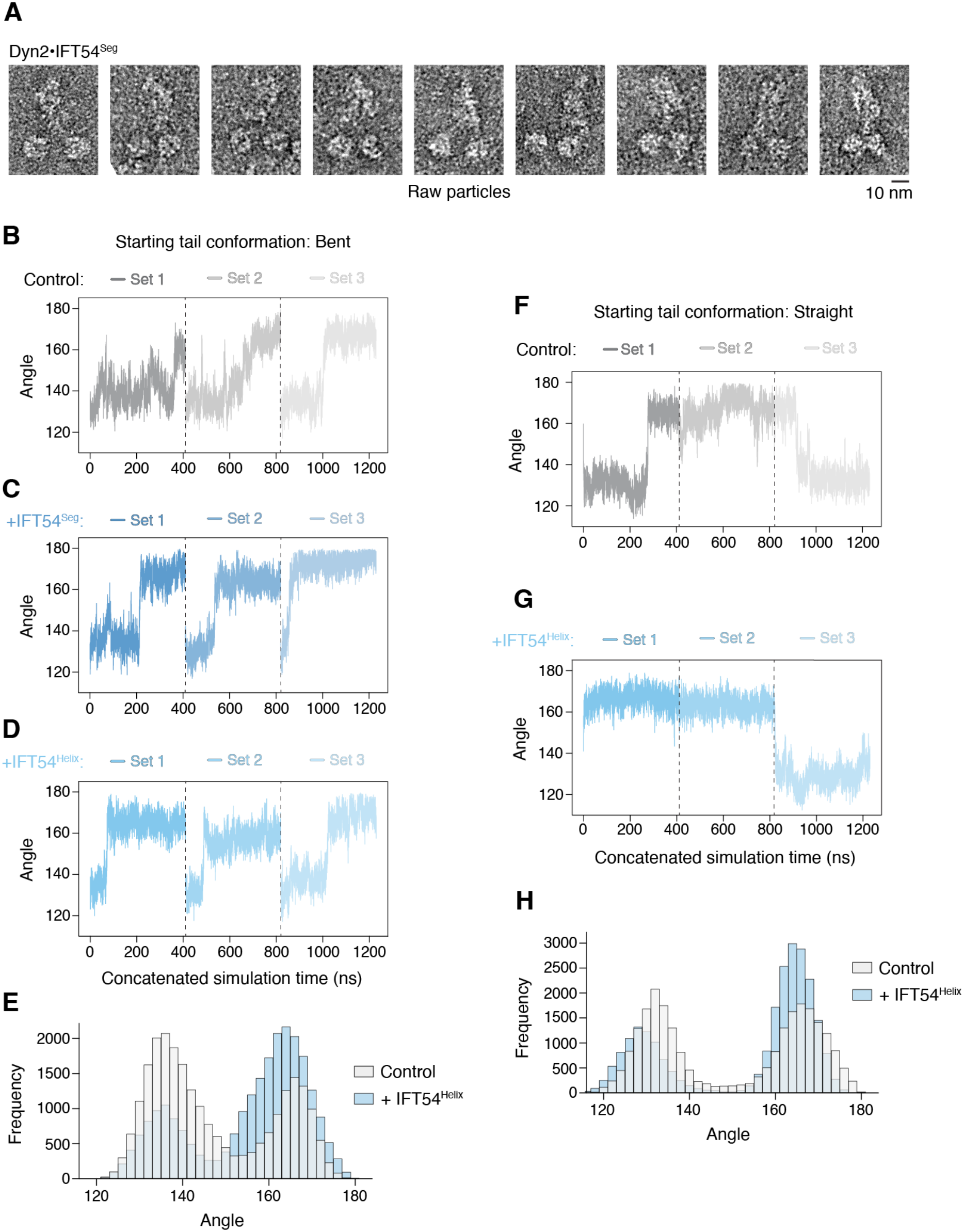
EM and molecular dynamics analysis of Dyn2•IFT54^*Seg*^. **A)** Representative raw images of individual Dyn2•IFT54^Seg^ particles illustrating the unstacked motor domains and conformational variability of the tail. **B–D)** Time series of DHC2 tail hinge angles from 3 independent MD simulations performed in the absence (B), and presence (C) of IFT54^Seg^, or the minimal α-helix of IFT54^Seg^ (IFT54^Helix^, D). Each simulation was run for 410 ns, starting from a model in which the DHC2•LIC3 tail adopted the bent conformation (starting hinge angle = 134°). The three independent trajectories are displayed consecutively along a concatenated time axis. All three runs containing IFT54 with its disordered regions (IFT54^Seg^) transitioned from the bent- to the straight-like regime within approximately 50–215 ns and remained predominantly straight. Removing the disordered regions while retaining the helical region (IFT54^Helix^) did not alter this behavior, with all three runs transitioning within approximately 75–202 ns. In contrast, simulations of the DHC2•LIC3 tail alone showed later or partial bent-to-straight transitions, occurring at approximately 191–385 ns. **E)** Distribution of hinge angles in the absence (gray) and presence (blue) of IFT54^Helix^ initiated from the bent DHC2•LIC3 tail conformation. The hinge-angle distribution closely resembles that observed for the DHC2•LIC3 tail bound to IFT54^Seg^ under the same starting conditions (See Fig. 5D). The combined angle distributions in the presence of IFT54 were dominated by the straight-like state, whereas the pooled distribution in its absence was dominated by the bent-like state. The bent-dominant distribution of the DHC2•LIC3 tail alone reflected later transitions, rather than an absence of straightening. **F–G)** Time series of DHC2 tail hinge angles from 3 independent MD simulations performed in the absence (F), and presence (G) of IFT54^Helix^. Each simulation was run for 410 ns, using a starting model in which the DHC2•LIC3 tail adopted the straight conformation (starting hinge angle = 158°). The three independent trajectories are displayed consecutively along a concatenated time axis. Without IFT54, the three runs followed distinct trajectories: one bent early and returned to the straight-like state after approximately 275 ns, one remained straight-like throughout, and one bent after approximately 100 ns and remained bent-like. With IFT54^Helix^ bound, two runs remained straight-like throughout, whereas the third bent within approximately 5 ns and remained bent-like. **H)** Distribution of hinge angles in the absence (gray) and presence (blue) of IFT54^Helix^ initiated from the straight DHC2•LIC3 tail conformation. The comparable representation of the bent- and straight-like states of the DHC2•LIC3 tail in the absence of IFT54 arose from differences among runs rather than frequent switching within each run. The greater straight-state sampling in the presence of IFT54 is consistent with the IFT54^Seg^ α-helix increasing the stability of the straight-like conformation relative to the bent-like conformation.

**Fig S7.**
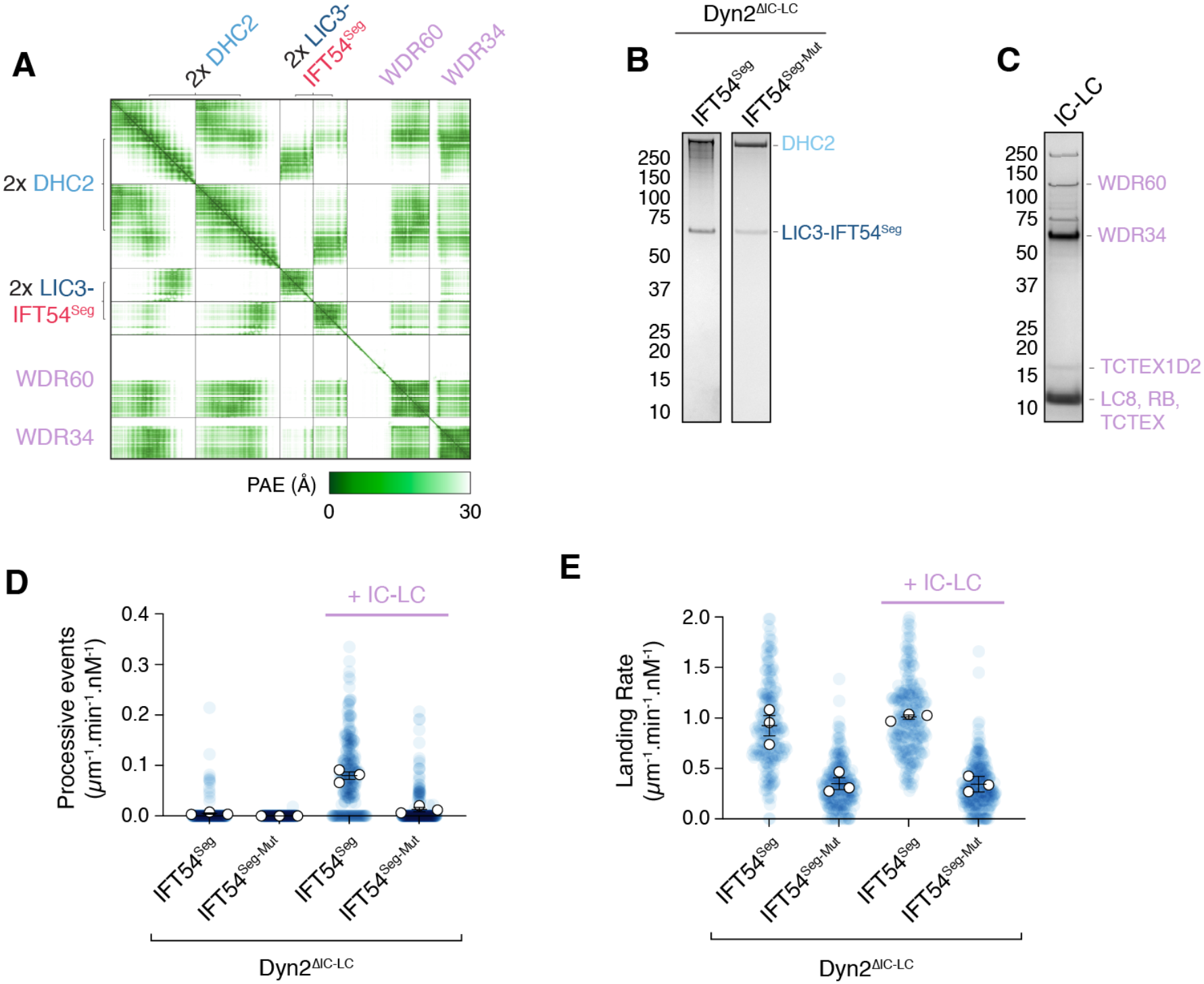
Further analysis of the dynein-2 tail and IC•LC subcomplex. **A)** Predicted aligned error (PAE) plot for the AlphaFold3-predicted complex of two copies of the human DHC2 tail, two copies of the LIC3-IFT54^Seg^ fusion, and single copies of WDR60 and WDR34 (see Fig. 5E). **B)** SDS-PAGE of purified Dyn2^ΔIC-LC^•IFT54^Seg^ and Dyn2^ΔIC-LC^•IFT54^Seg-mut^ subcomplexes. **C)** SDS-PAGE of purified IC-LC subcomplex. **D)**Number of processive events of Dyn2^ΔIC-LC^•IFT54^Seg^ and Dyn2^ΔIC-LC^•IFT54^Seg-mut^ alone (left) and after adding back the IC-LC subcomplex in *trans* (right). Measurements are shown per micrometer microtubule, per minute, per nM dynein-2. Average values per microtubule, blue circles; averages from each replicate, white circles. Black lines, mean (±SEM). Dyn2^ΔIC-LC^•IFT54^Seg^ n = 198 microtubules, Dyn2^ΔIC-LC^•IFT54^Seg-mut^ n = 222 microtubules, Dyn2^ΔIC-LC^•IFT54^Seg^ + IC-LC n = 233 microtubules, Dyn2^ΔIC-LC^•IFT54^Seg-mut^ + IC-LC n = 259, three technical replicates. One-way ANOVA followed by Kruskal-Wallis test values, Dyn2^ΔIC-LC^•IFT54^Seg^ vs Dyn2^ΔIC-LC^•IFT54^Seg^ + IC-LC p < 0.0001, Dyn2^ΔIC-LC^•IFT54^Seg^ vs Dyn2^ΔIC-LC^•IFT54^Seg-mut^, Dyn2^ΔIC-LC^•IFT54^Seg-mut^ + IC-LC p > 0.05. **E)**Microtubule landing rate of Dyn2^ΔIC-LC^•IFT54^Seg^ and Dyn2^ΔIC-LC^•IFT54^Seg-mut^ alone (left) and after adding back the IC-LC subcomplex in *trans* (right). Measurements are shown per micrometer microtubule, per minute, per nM dynein-2. Average values per microtubule, blue circles; averages from each replicate, white circles. Black lines, mean (±SEM). Dyn2^ΔIC-LC^•IFT54^Seg^ n = 198 microtubules, Dyn2^ΔIC-LC^•IFT54^Seg-mut^ n = 222 microtubules, Dyn2^ΔIC-LC^•IFT54^Seg^ + IC-LC n = 233 microtubules, Dyn2^ΔIC-LC^•IFT54^Seg-mut^ + IC-LC n = 259, three technical replicates. One-way ANOVA followed by Kruskal-Wallis test values, Dyn2^ΔIC-LC^•IFT54^Seg^ vs Dyn2^ΔIC-LC^•IFT54^Seg^ + IC-LC p > 0.05, Dyn2^ΔIC-LC^•IFT54^Seg^ vs Dyn2^ΔIC-LC^•IFT54^Seg-mut^, Dyn2^ΔIC-LC^•IFT54^Seg-mut^ + IC-LC p < 0.0001.

**Fig S8.**
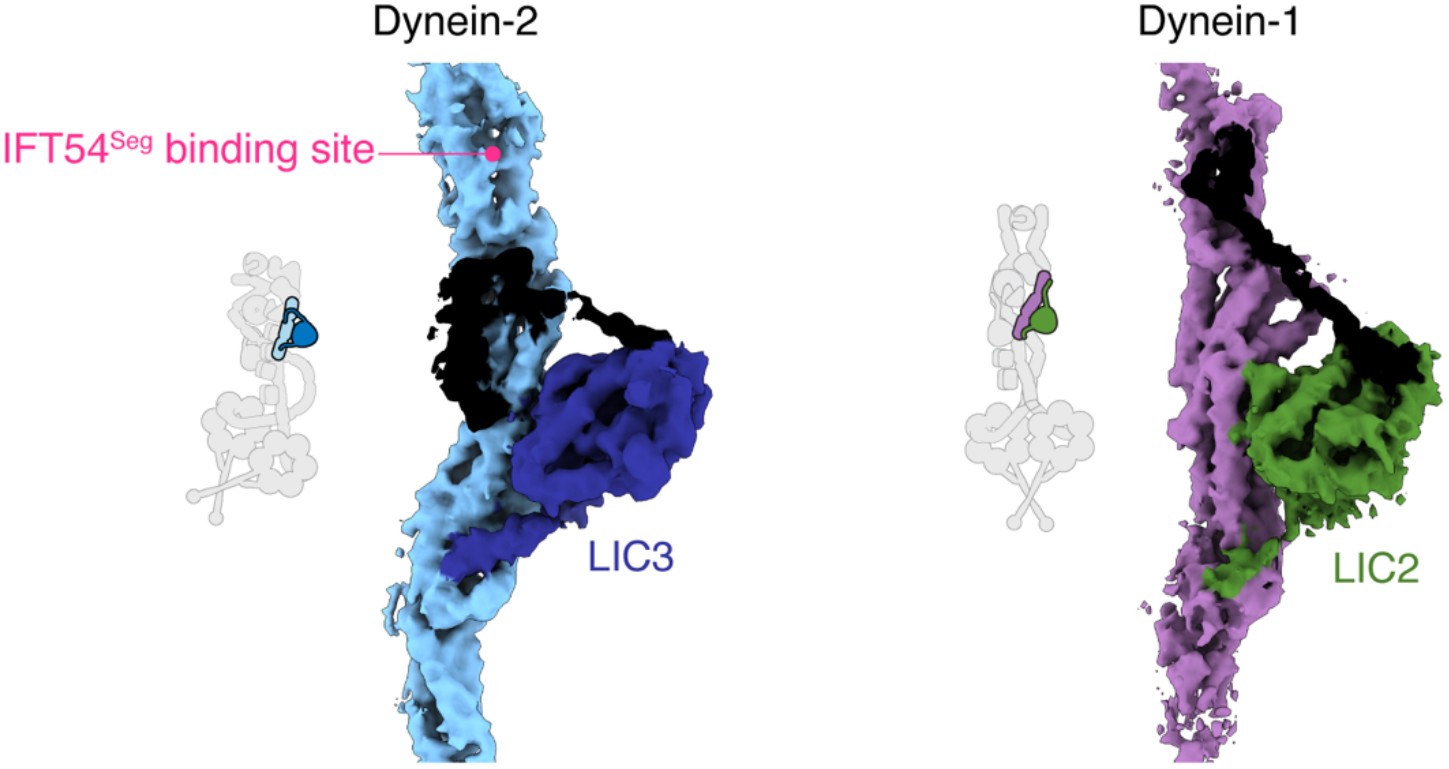
Differences in the path of the light-intermediate chain C-terminal region in dynein-1 and -2. Cryo-EM density maps of the dynein-2 (EMDB-4918) ^8^ and dynein-1 (EMDB-4171) ^35^ tail regions bound to their respective light-intermediate chains. An α-helix in the C-terminal region of dynein-1 LIC2 (black) occupies the same site as IFT54^Seg^ in dynein-2. In contrast, the C-terminal α-helix of dynein-2 LIC3 folds back toward the globular core of LIC3, leaving a vacant pocket for IFT54^Seg^ binding.

**Movie S1 – IFT54**^***Seg***^ **activates single-molecule dynein-2 motility along microtubules**.

Representative TIRF microscopy movies showing TMR-labeled dynein-2 molecules (yellow) and HiLite488-labeled microtubules (blue) for the indicated dynein-2 constructs. Dynein-2 exhibits robust directional movement along microtubules when fused to IFT54^Seg^, whereas the controls remain strongly autoinhibited. Images were acquired at 10 fps (frames per second) and playback is set at 60 fps (6x real-time speed).

**Movie S2 – Flexibility analysis of the dynein-2 tail**.

3D variability analysis of cryo-EM single particle data of the dynein-2 tail (EMDB-4918) reveals flexibility in the bent DHC2 copy (DHC2-B) about a hinge site adjacent to the IFT54^Seg^ binding site.

**Movie S3 – IFT54**^***Seg***^ **stabilizes straightening of DHC2 tail**.

Representative molecular dynamics trajectories showing the conformational dynamics of the DHC2•LIC3 tail in the absence (left) and presence (right) of IFT54^Seg^. DHC2 rapidly transitions to a straight state in the presence of IFT54^Seg^. Simulations are shown over the first 100 ns of each trajectory. Trajectories were temporally smoothed for visualization with a 10-frame averaging window, where each frame was sampled every 0.05 ns, and are displayed at an effective playback rate of 120 fps, corresponding to 6 ns of simulation time per second of movie.

